# *De novo* design of target-activated fluorogenic proteins with an expanded amino acid alphabet

**DOI:** 10.64898/2026.12.19.775462

**Authors:** Yihaofan Jiang, Yeyu Su, Wei Zhang, Wei Xie, Jiayi Zhang, Yuxuan Li, Yanjie Huang, Xiaoding Lou, Shuangjia Zheng, Tao Liu

**Affiliations:** State Key Laboratory of Natural and Biomimetic Drugs, Chemical Biology Center, Department of Molecular and Cellular Pharmacology, School of Pharmaceutical Sciences, Peking University, 38 Xueyuan Road, Haidian District, Beijing 100191, China; Global Institute of Future Technology, Shanghai Jiao Tong University, Shanghai, China; School of Data Science, Fudan University, Shanghai, China; State Key Laboratory of Biogeology and Environmental Geology, Faculty of Materials Science and Chemistry, China University of Geosciences, Wuhan, China

## Abstract

*De novo* protein design typically relies on 20 canonical amino acids, limiting chemical and functional space. However, current design pipelines optimize bound-state interactions rather than how binding reshapes the local environment of a functional residue. Here, we establish a computational workflow for designing target-activated fluorogenic proteins using the molecular rotor amino acid PAPd. Analyzing unbound and bound modeled features around PAPd across known protein-protein interactions defined residue-level criteria. Without prior binder screening, these criteria prioritized unvalidated *de novo* designs, yielding fluorescent biosensors across protein, small-molecule and DNA targets. A sparse interface graph neural network trained on first-round measurements further improved hit rates and fluorescence responses. We demonstrate that these *de novo* proteins enable wash-free live-cell imaging and conformation-sensitive tracking of target allosteric inhibition, providing a potential strategy for drug screening. Our approach expands the design of target-activated fluorogenic proteins and offers a general route to engineering *de novo* proteins with functional non-canonical amino acids.

## Main

*De novo* protein design using the 20 canonical amino acids has progressed rapidly, yielding binders for diverse targets^1–8^. However, the chemical repertoire of this natural alphabet limits the functions readily engineered beyond molecular recognition. This limitation is particularly evident when designing proteins with optical functions, which are widely sought in biomedicine for imaging and sensing. Recent studies have developed *de novo* proteins that bind and activate exogenous fluorogenic ligands ^9–13^, while others have coupled target recognition to separate reporter domains or constructed allosteric switches^14–22^. Yet combining target recognition and fluorescence activation in a single protein, without an exogenous fluorogen or a separate reporter domain, remains challenging. Genetic code expansion offers a direct alternative, enabling the incorporation of more than 200 non-canonical amino acids (ncAAs) with specialized properties at a single residue^23, 24^.

For optical applications, fluorescent ncAAs encode a fluorophore directly into peptides or proteins^25^, offering a way to pair molecular recognition with optical reporting in a single protein. Environment-sensitive variants further couple emission to microenvironmental changes^26–30^. The central design challenge is to identify sites where target binding induces the specific microenvironmental changes needed for fluorescence activation. However, current *de novo* design pipelines typically optimize intermolecular interactions rather than how binding reshapes the local environment of an individual functional residue. Because predicting which microenvironmental changes drive fluorescence activation remains difficult, engineering target-activated fluorescence has largely relied on experimental site scanning and directed evolution of previously validated binders or peptides ^31, 32^, approaches that do not readily scale to large, experimentally uncharacterized *de novo* libraries.

Here we use PAPd, a molecular rotor ncAA whose emission increases under steric confinement^29^, for the *de novo* design of target-activated fluorogenic proteins for protein, small-molecule and DNA. To achieve this, we first correlated modeled structural changes in PAPd upon binding with experimental fluorescence responses across established protein-protein interactions (PPIs), deriving a residue-level evaluation framework. Applying this framework to *de novo* binder libraries enabled discovery of biosensors across all three target classes. Training a sparse interface graph neural network on first-round experimental data further improved hit rates and fluorescence responses. Finally, we demonstrate that these target-activated fluorogenic proteins enable wash-free live-cell imaging and conformation-sensitive optical tracking of allosteric inhibition.

## Results

### A general framework for designing target-activated fluorogenic proteins

PAPd is a fluorescent molecular rotor with a donor-π-acceptor (D-π-A) architecture whose fluorescence increases when intramolecular rotation is restricted^33^. We reasoned that inserting PAPd at a designed interface where it remains relatively flexible in the unbound state but becomes sterically confined upon target engagement would create a target-activated fluorogenic protein that functions as a biosensor (**Fig. 1a**). However, the scarcity of structural and functional data for PAPd makes it challenging to explicitly optimize for target-activated fluorescence during *de novo* protein generation. We therefore decoupled PAPd incorporation from *de novo* generation and established a modular evaluation workflow to identify productive substitution sites across large binder libraries (**Fig. 1b**). Starting from binder libraries generated using BindCraft^3^, BoltzGen^34^, RFdiffusion3^6^ and PXDesign^35^, we systematically substituted individual interface residues with PAPd *in silico* and modeled the resulting variants in both unbound and target-bound states using AlphaFold 3^36^ and Boltz-2^37^. We evaluated candidate designs at two complementary levels: the local microenvironmental changes experienced by PAPd upon target binding and the global quality of the binder fold and binding interface. This joint evaluation enabled us to directly prioritize candidates without prior experimental validation of the parent binders. Selected candidates were experimentally characterized, and first-round fluorescence measurements guided subsequent optimization through graph neural network (GNN)-based active learning.

**Fig. 1.**
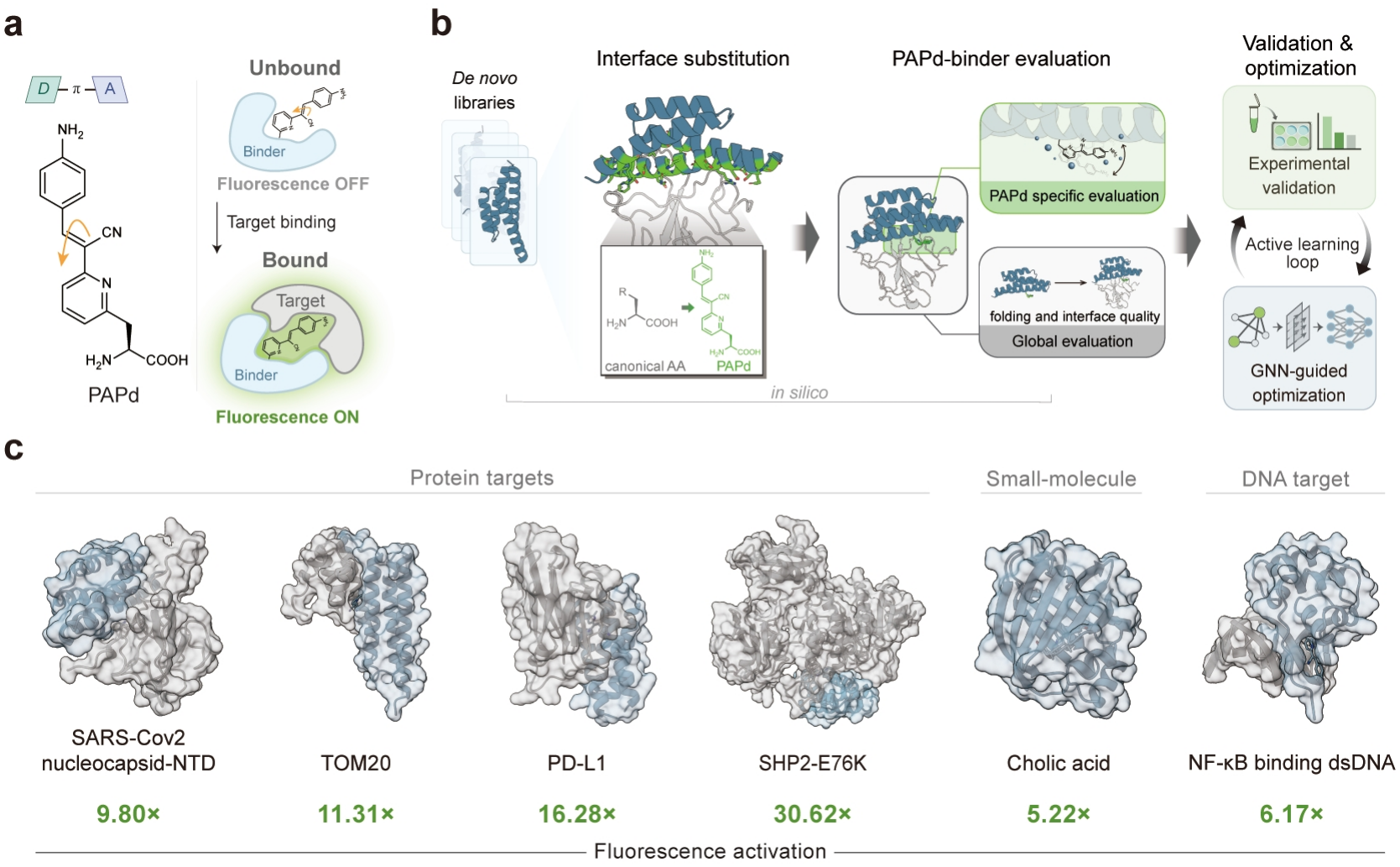
Design principle and workflow for *de novo* designed target-activated fluorogenic proteins. **a,** Chemical structure of the donor-π-acceptor (D-π-A) fluorescent molecular rotor PAPd (left; orange arrow indicates the intramolecular rotation) and schematic of the target-activated fluorescence mechanism (right). PAPd remains rotationally unrestricted in the unbound binder (fluorescence OFF) but becomes sterically confined upon target engagement (fluorescence ON). **b,** Workflow for engineering target-activated fluorogenic proteins. Starting from unvalidated *de novo* binder libraries, canonical interface residues are substituted *in silico* with PAPd, and the resulting unbound binders and target-bound complexes are evaluated for both local PAPd microenvironmental confinement (green box) and global folding and interface quality (grey box). Experimental fluorescence measurements of prioritized variants guide iterative refinement via graph neural network (GNN)-based active learning. **c,** Structural models of representative *de novo* biosensors (blue) in complex with protein, small-molecule, and DNA targets (grey). Green values below each complex denote experimentally measured maximum fold increases in fluorescence upon target binding.

Using this workflow, we designed *de novo* binders to function as fluorescent biosensors for four protein targets, a small-molecule, and DNA, achieving fluorescence activation ranging from 5.22- to 30.62-fold among the representative sensors (**Fig. 1c**).

A central challenge in developing this workflow was determining which local structural features distinguish productive PAPd incorporation sites from negative ones. To address this question, we first examined the positional dependence of PAPd fluorescence activation in two well-characterized PPI systems, the rapamycin-induced FKBP-FRB complex^38^ (**Fig. 2a**) and the Z_spa_-affibody complex^39^ (**Fig. 2d**). We systematically introduced PAPd at individual interface positions and paired *in silico* structural predictions with *in vitro* fluorescence titration measurements.

**Fig. 2.**
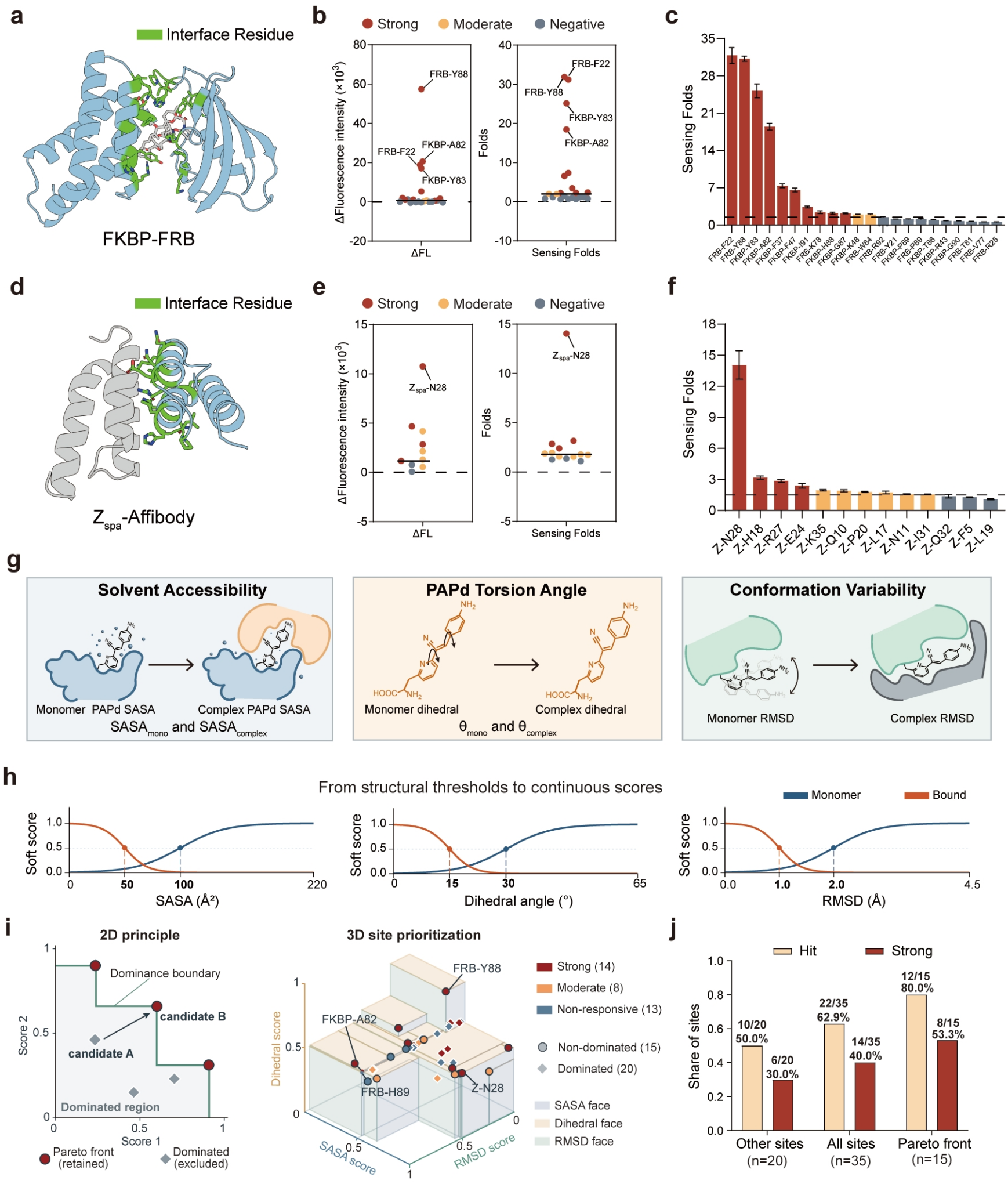
Characterization of PAPd fluorescence responses through interface scanning and structural analysis. **a,** Structure of the FKBP-FRB complex (PDB: 2FAP), with interface residues selected for PAPd substitution highlighted in green. **b,** Fluorescence intensity changes (ΔFL=FL_complex_-FL_mono_) and sensing folds across PAPd-substituted variants. Representative variants are indicated across negative (blue), moderate (orange) and strong (red) groups. **c,** Ranked sensing folds of PAPd substitutions at the FKBP-FRB interface. **d-f,** Corresponding structural representation, fluorescence responses and ranked sensing folds for the Z_spa_-affibody (PDB: 1H0T) interaction. **g,** Schematic illustration of PAPd structural descriptors, including changes in SASA, intramolecular torsion angles and conformational variability between the unbound binder and the binder-target complex. **h,** Sigmoid-based soft scoring functions for SASA, dihedral angle and RMSD in the monomeric and bound states. Dashed lines indicate the reference thresholds corresponding to a soft score of 0.5, with the sigmoid scale parameter set to 20% of the respective threshold. **i**, Schematic illustration of Pareto dominance in a two-dimensional score space (left) and three-dimensional Pareto-based prioritization of 35 interface sites using SASA, dihedral and RMSD scores (right). Non-dominated candidates (circles, n = 15) constitute the first Pareto front and are retained, whereas dominated candidates (diamonds, n = 20) are excluded from the first front. Marker colors indicate experimentally measured fluorescence response categories, and shaded surfaces delineate the dominated region. **j**, Retrospective comparison of hit rates and strong-response rates among other sites (n = 20), all interface sites (n = 35) and Pareto front sites (n = 15). Hits and strong responses are defined by sensing folds of ≥1.5 and ≥2.0, respectively. Data in **c, f** are presented as mean ± s.d. from three replicates.

Across all 35 interface variants, fluorescence activation showed pronounced positional dependence. Based on their sensing folds, variants were classified as negative (sensing fold < 1.5), moderately responsive (1.5 ≤ sensing fold < 2.0), and strongly responsive (≥ 2.0-fold). In the FKBP-FRB system, four interface positions (FRB-F22, FRB-Y88, FKBP-Y83, and FKBP-A82) exhibited more than 10-fold fluorescence activation upon complex formation, with the highest activation exceeding 30-fold (**Fig. 2b,c**). Similarly, interface scanning of the Z_spa_-affibody complex identified Z-N28PAPd with a strong 14.04-fold response, whereas the other tested positions showed lower responses (**Fig. 2e, f**).

Superposing the predicted Z_spa_-N28PAPd-affibody complex onto the wild-type NMR structure revealed an unexpected side-chain rearrangement: whereas the native Asn28 side chain points away from the binding interface into bulk solvent, the bulkier PAPd side chain was predicted to adopt an inward-facing conformation that packed directly against the affibody surface (**Supplementary Fig. 1**). This observation suggests that PAPd incorporation can create fluorogenic sites that would not be apparent from wild-type complex alone.

Changes in solvent accessibility upon complex formation have previously been used to identify sites for attaching environment-sensitive fluorophores^40^. For molecular rotors such as PAPd, however, solvent accessibility alone does not adequately capture the steric restriction of intramolecular rotation that governs fluorescence activation. To quantify these microenvironmental differences and identify structural descriptors associated with fluorescence activation, we compared six structural parameters between the unbound monomer and target-bound complex models, encompassing solvent-accessible surface area (SASA_mono_, SASA_complex_), intramolecular dihedral angles (θ_mono_, θ_complex_), and conformational variability assessed by root mean square deviation (RMSD_mono_ and RMSD_complex_) (**Fig. 2g**).

Across the six z-score-standardized descriptors, representative high- and low-response variants within the same scaffold showed distinct profiles (**Supplementary Fig. 2b**). The six-dimensional distances (*d*_6D_) were 1.34 between Z-N28PAPd (14.04-fold) and Z-Q32PAPd (1.37-fold) and 1.39 between FKBP-A82PAPd (18.46-fold) and FKBP-R43PAPd (0.80-fold). Within each pair, variants exhibited similar values for some descriptors but diverged markedly in others, with the most discriminating features differing between scaffolds. Moreover, torsion angles alone do not capture the surrounding steric barriers to rotor twisting. These comparisons indicate that no single structural descriptor suffices across different scaffolds, motivating a multi-parameter framework that evaluates torsional geometry alongside solvent exposure and conformational variability.

Given the limited number of experimentally characterized variants (*n* = 35), support vector regression with a radial basis function kernel^41^ showed poor performance under leave-one-out cross-validation (*R*² = −0.072, Spearman’s *ρ* = 0.039; **Supplementary Fig. 2a**). We therefore formulate practical selection criteria based on physical considerations of molecular rotor activation rather than directly predicting fluorescence responses. We reasoned that favorable PAPd incorporation sites should provide a relatively unconstrained microenvironment in the unbound state while promoting solvent burial and conformational restriction upon target engagement^42, 43^. Guided by these considerations and inspection of the six structural descriptors, we established a set of expert-defined reference thresholds: SASA_mono_ > 100 Å² and SASA_complex_ < 50 Å², θ_mono_ > 30° and θ_complex_ < 15°, and RMSD_mono_ > 2 Å and RMSD_complex_ < 1 Å. However, applying these criteria as binary filters would impose abrupt distinctions between structurally similar candidates near the thresholds, potentially excluding otherwise favorable incorporation sites.

To translate these expert-defined criteria into continuous quantitative scores, we replaced binary thresholds with sigmoid-based soft-gating functions, assigning each structural parameter a suitability score between 0 and 1 according to its preferred optimization direction (**Fig. 2h**). The unbound- and bound-state scores were then averaged within each descriptor category, yielding three composite scores representing solvent accessibility, torsional geometry and conformational variability.

To accommodate potential trade-offs among these structural dimensions without prescribing their relative importance, we performed Pareto non-dominated sorting^44^ based on the three composite scores (**Fig. 2i**). This procedure prioritized 15 of the 35 experimentally characterized positions without directly incorporating their measured fluorescence responses into the ranking. Retrospective evaluation showed that the Pareto front achieved a hit rate of 80.0% (12/15) and a strong-response rate of 53.3% (8/15), compared with 62.9% (22/35) and 40.0% (14/35) across all tested positions, respectively (**Fig. 2j**). The first Pareto front recovered 12 of the 22 responders and eight of the 14 strong responders, including all five sites with more than tenfold activation.

### *De novo* design and optimization of fluorescent sensors across diverse targets

Using these structural criteria for initial screening, we next tested whether our workflow could prospectively generate *de novo* binders as target-activated fluorogenic proteins. We first selected the N-terminal domain of the SARS-CoV-2 nucleocapsid protein (NTD) as a proof-of-concept target, as previous studies have shown that the immunodominant human antibody response against the SARS-CoV-2 nucleocapsid protein maps to a key peptide epitope^45, 46^, making it a biologically relevant and structurally well-defined model target.

Using this workflow, we tested 36 candidates in an initial zero-shot screen, of which 17 (17/36; 47.2% hit rate) exhibited ≥1.5-fold fluorescence enhancement upon addition of NTD, comprising 12 strong responders (≥ 2.0-fold; 33.3%) and 5 moderate responders (1.5 ≤ sensing fold < 2.0; 13.9%) (**Fig. 3e, g** and **Supplementary Fig. 3**). To select a representative first-round hit for detailed characterization, we evaluated the half maximal effective concentration (EC_50_) across six variants exhibiting > 3-fold fluorescence activation (**Fig. 3b** and **Supplementary Fig. 4**). Among these, 17-100-Met21PAPd (**Fig. 3a**) exhibited the lowest EC_50_ (2.23 ± 0.29 μM; **Supplementary Fig. 4)** alongside a 5.02-fold fluorescence activation (**Fig. 3b, j**) and a biolayer interferometry (BLI) dissociation constant (*K*_D_) of 5.60 ± 0.33 μM (**Fig. 3k**), compared with that of the unmodified wild-type (WT) binder (*K*_D_ = 16.89 ± 3.00 μM; **Supplementary Fig. 5a**). To verify the structural accuracy of our computational design, we determined the X-ray crystal structure of 17-100-Met21PAPd in complex with NTD at a resolution of 2.75 Å (PDB ID: 48YJ, **Supplementary Fig. 6a**). While the overall backbone fold and binding geometry closely matched our computational model, the electron density map resolved only the proximal pyridine ring of PAPd, with missing density for the distal aniline moiety.

**Fig. 3.**
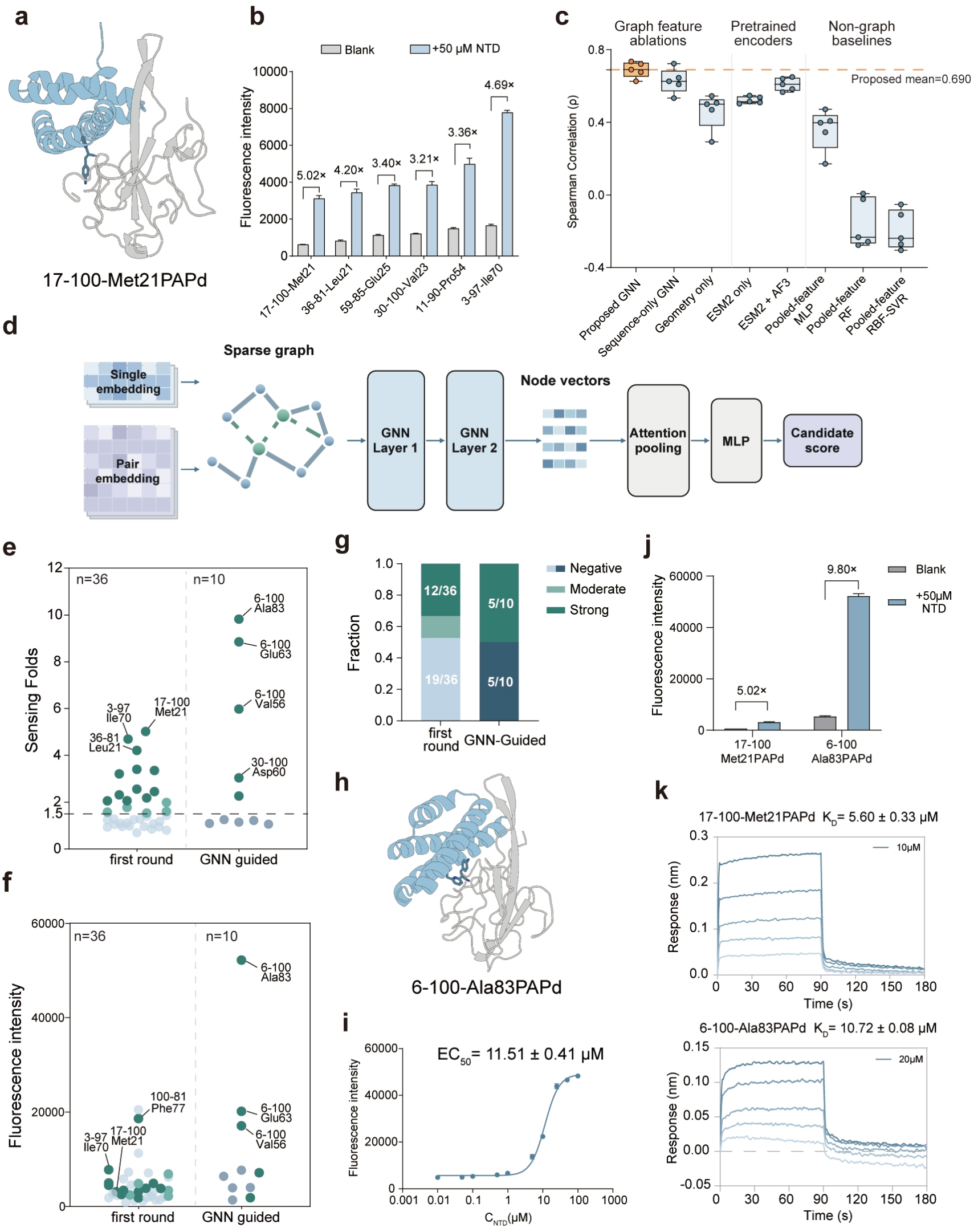
*De novo* design and GNN-guided optimization of target-activated fluorogenic proteins targeting SARS-CoV-2 NTD. **a,** Predicted structural model of the first-round lead sensor 17-100-Met21PAPd (blue) in complex with NTD (grey), with the PAPd side chain shown as sticks. **b,** Fluorescence intensities and fold activation of six representative candidates from the first-round screen in the absence (Blank) or presence of 50 μM NTD. **c,** Comparison of model performance on the first-round dataset (*n* = 36), evaluated by Spearman’s rank correlation coefficient (*ρ*) using fivefold cross-validation across five independent random seeds. The GNN is compared with graph feature ablations, baselines using pretrained protein representations, and non-graph machine-learning models. Each point represents the cross-validation performance for one random seed. Boxes indicate the median and interquartile range, with whiskers extending to the minimum and maximum values. The dashed orange line denotes the mean Spearman correlation of the proposed GNN (*ρ* = 0.690). **d,** Architecture of the GNN for experiment-guided optimization. AlphaFold 3 monomer single and pair representations are used to construct a directed sparse graph connecting local sequence neighbors and top-k non-local neighbors selected by the L2 norm of the pair embedding. Two successive edge-conditioned graph convolution layers update node representations, which are aggregated through attention pooling and processed by a multilayer perceptron (MLP) to predict fluorescence responses and rank candidates. **e, f,** Sensing folds (**e**) and absolute fluorescence intensities (**f**) of candidates evaluated in the first-round zero-shot screen (n=36) and the GNN-guided round (n=10). Each dot represents one candidate; the dashed line in **e** indicates the 1.5-fold activation threshold. **g,** Fractions of candidates classified as negative (sensing fold < 1.5), moderate (1.5 ≤ sensing fold < 2.0) and strong responders (sensing fold ≥ 2.0) in each round. Numbers denote candidate counts relative to total variants tested. **h**, Predicted structural model of the optimized sensor 6-100-Ala83PAPd (blue) bound to NTD (grey). **i,** Fluorescence titration of 6-100-Ala83PAPd with NTD. **j,** Comparison of fluorescence intensities of 17-100-Met21PAPd and 6-100-Ala83PAPd in the absence (Blank) or presence of 50 μM NTD, showing 5.02- and 9.80-fold fluorescence activation, respectively. **k,** BLI analysis of 17-100-Met21PAPd (top; twofold serial dilutions from 10 μM) and 6-100-Ala83PAPd (bottom; twofold serial dilutions from 20 μM) binding to NTD. Data in **b, i,** and **j** are presented as mean ± s.d. from three replicates.

To further improve fluorescence activation fold and brightness beyond the initial screen, we implemented a round of GNN-guided optimization. Using fluorescence measurements from the initial 36 candidates, we trained a lightweight graph neural network (GNN) that operates on a directed sparse graph built from the single and pair representations of the structure prediction model to predict fluorescence responses and rank remaining candidates (**Fig. 3d**). Across fivefold cross-validation with five random seeds, our GNN achieved the highest mean Spearman rank correlation (*ρ* = 0.690) among the evaluated models, including feature-ablation variants, baselines using pretrained protein representations (ESM-2^47^ and AlphaFold3^36^), and non-graph machine-learning approaches (MLP, random forest and RBF-SVR) (**Fig. 3c** and **Supplementary Fig. 10a**). Using this GNN, we prioritized and experimentally evaluated 10 second-round variants (**Fig. 3e, f** and **Supplementary Fig. 3**). While the overall hit rate remained comparable given the modest second-round sample size (50.0% versus 47.2%), all five second-round hits were strong responders (5/10; **Fig. 3g**), enabling enrichment of high-performing variants on productive parent scaffolds such as 6-100. In particular, the top-performing variant, 6-100-Ala83PAPd (**Fig. 3h**), achieved a 9.80-fold fluorescence activation upon NTD binding (EC_50_ = 11.51 ± 0.41 μM; **Fig. 3i**) alongside a 16.8-fold higher target-bound fluorescence intensity relative to the representative sensor, 17-100-Met21PAPd, from the first round (**Fig. 3j**), while retaining binding affinity comparable to that of its wild-type counterpart (*K*_D_ = 10.72 ± 0.08 μM versus 8.36 ± 0.56 μM for WT; **Fig. 3k** and **Supplementary Fig. 5b**). We further solved the crystal structure of 6-100-Ala83PAPd, which crystallized in an unbound form containing two binder molecules per asymmetric unit. Within this crystal structure, we observed well-defined electron density and spatial orientation for the PAPd side chain that closely agreed with predicted models constrained to the same dimeric arrangement (PDB ID: 48YI; **Supplementary Fig. 6b**), supporting that our modeling captures the local side-chain conformation of PAPd within a defined protein pocket.

Testing whether these structural evaluation criteria generalize beyond NTD, we next targeted the cytosolic receptor domain of the mitochondrial outer membrane translocase subunit TOM20. Of the twelve zero-shot designs selected, eleven were successfully expressed and evaluated, with six showing ≥1.5-fold and three showing ≥2.0-fold fluorescence activation upon TOM20 addition (Supplementary Fig. 7a). TOM20 binder11-Gly14PAPd combined high brightness with an 11.31-fold fluorescence activation at saturation (EC_50_ = 21.52 ± 1.50 μM; Supplementary Fig. 7b, c). BLI measurements fitted to a 2:1 binding model yielded apparent dissociation constants of K_D1_ = 6.68 ± 2.06 μM and K_D2_ = 0.90 ± 0.07 μM for TOM20 binder11-Gly14PAPd, compared with those of the parent TOM20 binder11-WT (K_D1_ = 9.08 ± 0.37 μM and K_D2_ = 0.21 ± 0.09 μM; Supplementary Fig. 7d, e). Having established that interfacial PAPd incorporation generates biosensors without disrupting target binding across *de novo* protein scaffolds, we next asked whether this workflow could be extended to small-molecule and DNA targets.

Small-molecules generally bury less surface area than protein partners, which may limit their ability to restrict rotor rotation. This provides a stricter test of whether ligand binding alone can sterically confine an exposed PAPd residue enough to activate fluorescence (**Fig. 4a**). Using cholic acid (CHD) as a model ligand, the initial screen of 19 zero-shot designs yielded an overall hit rate of 15.8% (3/19 variants with sensing fold ≥ 1.5), including two moderately responsive variants (2/19, 10.5%) and a single strong responder (1/19, 5.3%), 2192-Thr68PAPd (**Supplementary Fig. 8**). This initial lead exhibited a 3.06-fold concentration-dependent fluorescence enhancement upon CHD titration (EC_50_ = 40.11 ± 3.58 μM; **Supplementary Fig. 9a, b**).

**Fig. 4.**
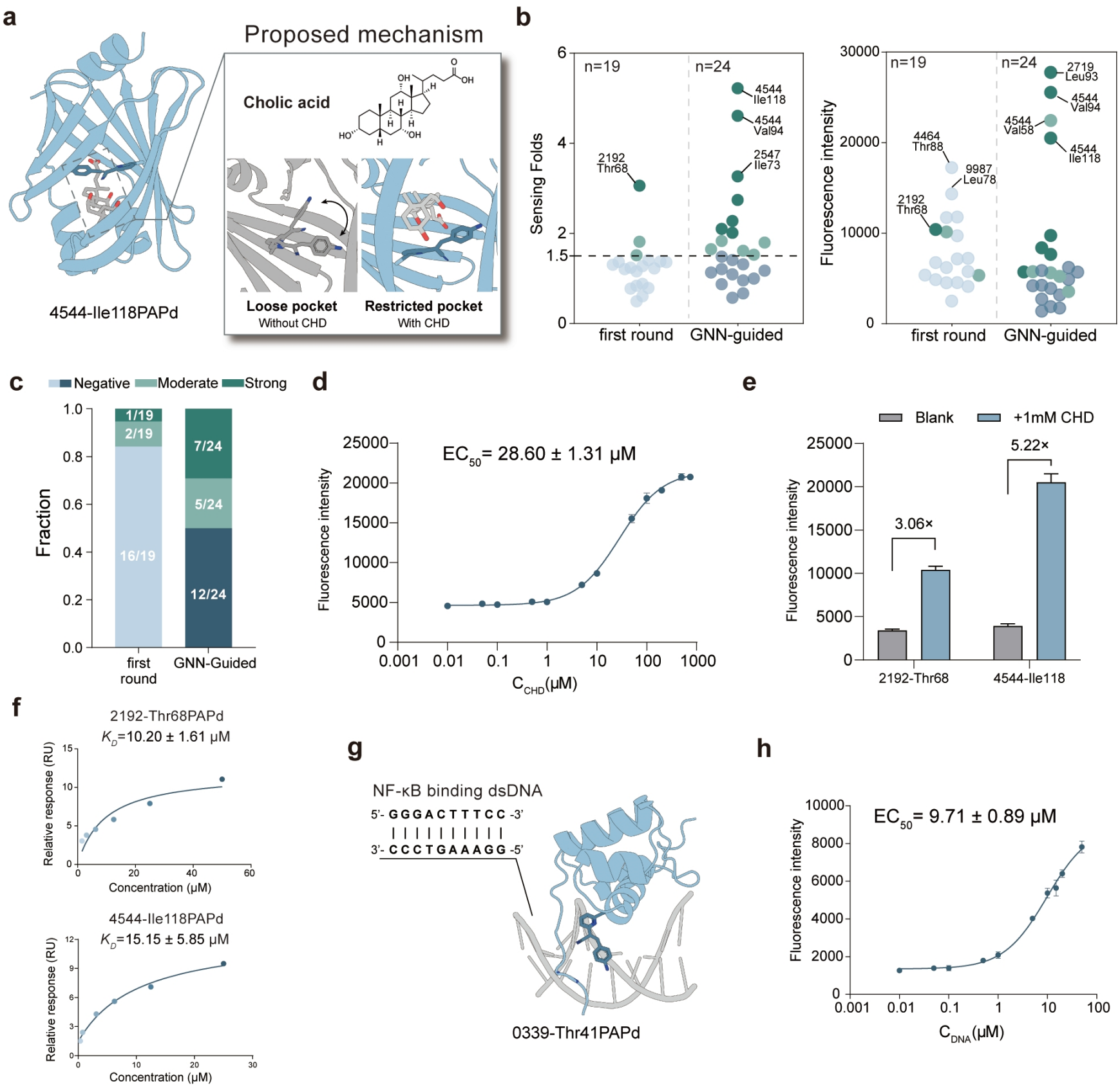
PAPd-containing fluorescent sensors for small-molecule and DNA targets. **a,** Chemical structure of CHD, predicted structure of the CHD sensor 4544-Ile118PAPd and proposed structural model illustrating changes in the PAPd-binding pocket upon CHD binding. **b,** Sensing folds (left) and fluorescence intensities (right) of candidates from the first-round screen and GNN-guided round. Each point represents one candidate; 19 and 24 candidates were tested in the respective rounds. The dashed line indicates a sensing fold of 1.5. **c,** Fractions of candidates classified as negative (sensing fold < 1.5), moderate (1.5 ≤ sensing fold < 2.0) and strong responders (sensing fold ≥ 2.0) in each round. Numbers indicate the corresponding candidate counts relative to the total number tested. **d,** Fluorescence titration of 4544-Ile118PAPd (10 μM) with CHD. **e,** Comparison of fluorescence intensities of 2192-Thr68PAPd and 4544-Ile118PAPd in the absence or presence of 1 mM CHD, showing 3.06- and 5.22-fold activation, respectively. **f,** SPR steady-state analysis of CHD binding to 2192-Thr68PAPd (top) and 4544-Ile118PAPd (bottom). Representative steady-state affinity fits from one experiment are shown. *K_D_* values represent mean ± s.d. from n=3 independent experiments. **g,** Predicted structure of the 0339-Thr41PAPd-DNA complex and the designed NF-κB binding dsDNA sequence. **h,** Fluorescence titration of 0339-Thr41PAPd (10 μM) with DNA. Data in **d, e** and **h** are presented as mean ± s.d. from three replicates.

To further improve sensor performance, we trained the GNN on first-round fluorescence measurements (**Supplementary Fig. 10b**) and experimentally evaluated 24 newly prioritized variants. The optimization round increased the overall hit rate more than threefold to 50.0% (12/24), comprising 20.8% moderate responders (5/24) and 29.2% strong responders (7/24). High-performing variants were enriched on productive parent scaffolds such as 4544, yielding multiple variants that surpassed the initial lead in absolute fluorescence intensity or sensing fold, including 4544-Ile118PAPd, 4544-Val94PAPd, 2547-Ile73PAPd, and 2719-Leu93PAPd, with 4544-Ile118PAPd and 4544-Val94PAPd outperforming the initial lead in both metrics (**Fig. 4b,c** and **Supplementary Fig. 8**). Dose-dependent titration of the top variant 4544-Ile118PAPd with CHD yielded an EC_50_ of 28.60 ± 1.31 μM (**Fig. 4d**), achieving a 5.22-fold fluorescence activation with substantially higher overall intensity than 2192-Thr68PAPd (3.06-fold; **Fig. 4e**). Surface plasmon resonance (SPR) analysis further confirmed direct binding of CHD to both 2192-Thr68PAPd (K_D_ = 10.20 ± 1.61 μM) and 4544-Ile118PAPd (K_D_ = 15.15 ± 5.85 μM; **Fig. 4f**).

Nucleic acid interfaces differ markedly from protein and small-molecule pockets in electrostatics and groove geometry. Extending our workflow to a double-stranded DNA (dsDNA) target containing the NF-κB consensus sequence (5’-GGGACTTTCC-3’)^48^ yielded the sensor 0339-Thr41PAPd **(Fig. 4g**). Titration of 0339-Thr41PAPd with target dsDNA yielded a 6.17-fold fluorescence increase with an EC_50_ of 9.71 ± 0.89 μM (**Fig. 4h**), extending this design workflow to dsDNA recognition

### Wash-free live-cell imaging and conformation-sensitive tracking of SHP2 allosteric inhibition

Finally, we evaluated the utility of designed PAPd biosensors for live-cell imaging and dynamic protein conformation sensing. For cell-surface target detection, we designed binders targeting PD-L1 and identified a highly responsive variant, PD-L1 binder-Val81PAPd (**Fig. 5a**). Purified PD-L1 binder-Val81PAPd exhibited strong concentration-dependent fluorescence enhancement upon addition of recombinant PD-L1 (16.28-fold activation, EC_50_= 2.55 ± 0.10 μM; **Fig. 5b**), with apparent dissociation constants determined by BLI (*K*_D1_ = 4.82 ± 0.62 μM and *K*_D2_ = 3.32 ± 0.22 μM) comparable to those of the wild-type binder (*K*_D1_ = 6.16 ± 0.23 μM and *K*_D2_ = 9.08 ± 0.38 μM; **Fig. 5c** and **Supplementary Fig. 11b**). Flow cytometry confirmed dose-dependent, selective PAPd fluorescence labeling of PD-L1-positive cell populations under wash-free conditions, with the PD-L1-negative population remaining near baseline (**Fig. 5d**). Consistently, wash-free confocal imaging of PD-L1-overexpressing HEK293T cells incubated with PD-L1 binder-Val81PAPd revealed clear plasma membrane staining that colocalized with anti-PD-L1 immunofluorescence, whereas control cells lacking PD-L1 or sensor showed negligible background (**Fig. 5e** and **Supplementary Fig. 11a**).

**Fig. 5.**
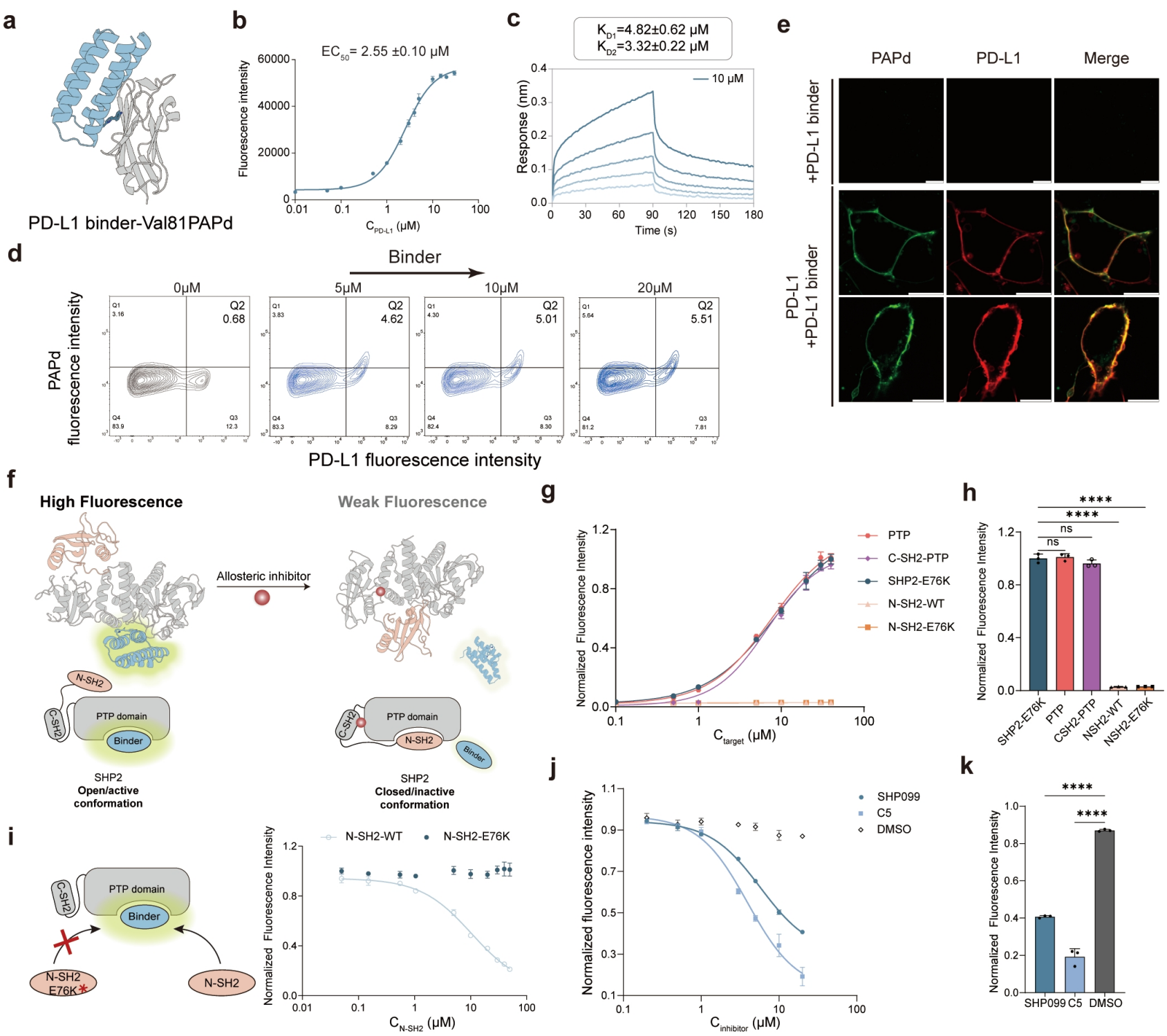
Wash-free PD-L1 imaging and SHP2 conformation sensing using PAPd-containing binders. **a,** Predicted structure of the PD-L1 binder-Val81PAPd complex. **b,** Concentration-dependent fluorescence response of the PAPd-containing binder to PD-L1. **c,** BLI analysis for the interaction between the binder and PD-L1, fitted using a 2:1 binding model. **d,** Flow cytometry contour plots of PAPd versus PD-L1 fluorescence at binder concentrations of 0, 5, 10 and 20 μM. **e,** Representative wash-free confocal images showing PAPd (green), PD-L1 (red) and merged channels under the indicated conditions. Scale bars, 10 μm. **f,** Proposed model of SHP2 conformation sensing. Binder recognition of open SHP2 enhances fluorescence, whereas allosteric inhibitors favor the closed state and reduce the signal (reference PDB: 6CRF and 6CRG). **g,** Concentration-dependent fluorescence responses to full-length SHP2-E76K and the indicated SHP2 domain constructs (PTP, C-SH2-PTP, N-SH2-WT and N-SH2-E76K). **h,** Comparison of normalized fluorescence intensities for the constructs shown in **g**. **i,** Fluorescence competition assay with 10 μM SHP2 binder, 10 μM C-SH2-PTP and increasing concentrations of isolated N-SH2-WT or N-SH2-E76K. N-SH2-WT reduced fluorescence in a concentration-dependent manner, whereas N-SH2-E76K had little effect, consistent with N-SH2-WT interfering with binder engagement. **j,** Concentration-dependent reduction in sensor fluorescence by SHP099 and C5, with DMSO as the vehicle control. **k,** Comparison of normalized fluorescence intensities after treatment with 20 μM SHP099, 20 μM C5 or the DMSO vehicle. Data in **b** and **g-k** are shown as mean ± s.d. from three replicates. In **h** and **k**, statistical significance was assessed by ordinary one-way ANOVA followed by Dunnett’s multiple-comparisons test (compared with SHP2-E76K in **h** and DMSO in **k**); **** denotes P < 0.0001, and ns indicates no significant difference.

Beyond detecting a surface target in living cells, we investigated whether conformation-sensitive PAPd binders could report allosteric transitions in the non-receptor protein tyrosine phosphatase SHP2 (**Fig. 5f)**. SHP2 is a key positive regulator of the RAS-MAPK signaling pathway and frequently harbors gain-of-function oncogenic mutations, such as the recurrent E76K substitution in leukemia and solid tumors^49, 50^. The E76K mutation at the N-SH2/PTP interface disrupts intramolecular autoinhibition, releasing the N-SH2 domain and exposing the catalytic PTP surface to shift SHP2 into an open, constitutively active state. Allosteric inhibitors such as SHP099 counteract this activation by locking SHP2 in its closed, autoinhibited conformation and suppressing phosphatase activity^51, 52^. Accordingly, we designed a PAPd sensor targeting the exposed PTP interface to turn on fluorescence upon binding open, active SHP2, whereas a return to the closed, autoinhibited conformation disrupts sensor engagement at this interface and reduces fluorescence (**Fig. 5f**).

To characterize this conformational gating mechanism *in vitro*, we systematically evaluated sensor fluorescence activation across the constitutively active SHP2-E76K mutant and a panel of domain-truncation constructs. Our lead sensor, SHP2 binder-Ile59PAPd, exhibited robust dose-dependent fluorescence activation in the presence of full-length SHP2-E76K, with 30.62-fold activation. Its dose-response profile closely mirrored those of the isolated PTP domain and the C-SH2-PTP construct, whereas isolated N-SH2 domains (N-SH2-WT and N-SH2-E76K) elicited no response (*P* < 0.0001; **Fig. 5g,h**). Consistently, BLI analysis showed comparable binding affinities across SHP2-E76K, isolated PTP, and C-SH2-PTP (K_D1_ = 911 ± 22 nM, 900 ± 26 nM and 842 ± 29 nM, respectively), while detecting no quantifiable binding to either N-SH2 construct (**Supplementary Fig. 12b, 13**). Furthermore, because the E76K mutation in N-SH2 drives SHP2 into its active conformation, we titrated exogenous N-SH2-WT or N-SH2-E76K into pre-assembled equimolar (1:1) complexes of the sensor and C-SH2-PTP. Exogenous N-SH2-WT caused a pronounced, dose-dependent decrease in fluorescence intensity, whereas autoinhibition-defective N-SH2-E76K had virtually no effect (**Fig. 5i**), confirming that autoinhibitory N-SH2 docking competes with sensor engagement at the PTP interface. Using this conformational sensitivity, we evaluated two previously reported allosteric inhibitors, SHP099^51^ and C5^53^, the latter of which exhibits stronger binding potency toward SHP2-E76K, to test whether inhibitor-induced closure of SHP2-E76K could be directly monitored via fluorescence readout (**Supplementary Fig. 12a**). Both inhibitors reduced sensor fluorescence in a dose-dependent manner relative to DMSO (P < 0.0001; **Fig. 5j,k**), with C5 producing a more pronounced reduction in fluorescence, consistent with its stronger reported inhibitory potency against SHP2-E76K^53^. Together, these results establish a homogeneous optical assay for SHP2 allosteric modulators.

## Discussion

Incorporating PAPd directly within a *de novo* binding interface unites target recognition and fluorescence activation within a single protein, overcoming the modular multi-domain constraints of the 20 canonical amino acids. Structural criteria derived from unbound and bound models guided the discovery of sensors for protein, small-molecule, and DNA targets without prior target-specific fluorescence measurements. Using first-round measurements, a sparse interface GNN prioritized candidates for a second round of testing, yielding higher hit rates or stronger fluorescence responses in selected systems. The resulting probes also enabled wash-free live-cell imaging and provided a homogeneous, conformation-sensitive optical readout of SHP2 modulation by allosteric inhibitors.

For decades, *de novo* protein design has focused primarily on static molecular recognition, whereas genetic code expansion has largely relied on installing synthetic residues into natural scaffolds whose pockets were not evolved to control them. Although physics-based methods^54, 55^ and recent all-atom generative frameworks^56, 57^ have begun designing and optimizing binders across a wider range of chemistries, programming conditional activity requires shifting the residue’s microenvironment between the unbound and bound states, a transition still difficult to quantify *in silico* from structure generation alone. Pairing small-scale experimental profiling with two-state physical descriptors captures these structure-function relationships without exhaustive screening, providing a transferable route to define switching rules for other ncAAs. Integrating such state-aware criteria into generative models will enable the native co-design of bespoke protein microenvironments and non-canonical chemistries, turning compact *de novo* scaffolds into programmable, target-gated devices for sensing and actuating dynamic biology.

## Methods

### De novo design of PAPd-containing binder libraries

Initial binder libraries were generated using BindCraft, BoltzGen, and RFdiffusion3 (RFD3). For each binder-target complex, binder residues within 5.0 Å of the target (heavy-atom distance) were mutated *in silico* to PAPd. The resulting sequences were modeled in both apo and holo states using AlphaFold3 or Boltz2. Several candidates were then selected for synthesis and experimental validation based on complex confidence metrics (ipTM, pLDDT, and backbone RMSD relative to the input design) and local PAPd structural features (side-chain RMSD, solvent-accessible surface area, and dihedral angles).

### Structural descriptor scoring and Pareto prioritization

To evaluate local microenvironmental changes around PAPd upon target engagement, six structural descriptors were extracted from the predicted monomer and complex ensembles: PAPd side chain solvent-accessible surface area (SASA_mono_ and SASA_complex_), intramolecular dihedral angle between the donor and acceptor aromatic rings (*θ*_mono_ and *θ*_complex_), and side-chain heavy-atom RMSD across the five diffusion samples after backbone alignment ( RMSD_mono_ and RMSD_complex_). For benchmarking across the 35 experimentally characterized model interface variants (FKBP–FRB and Zspa–affibody), descriptors were standardized to z-scores and evaluated using radial-basis-function support vector regression (RBF-SVR) under leave-one-out cross-validation (LOOCV).

For zero-shot candidate prioritization, each structural descriptor *x* was converted into a continuous suitability score between 0 and 1 using a sigmoid soft-gating function centered at an expert-defined reference threshold *x*_0_ with a transition scale *τ* = 0.2*x*_0_:

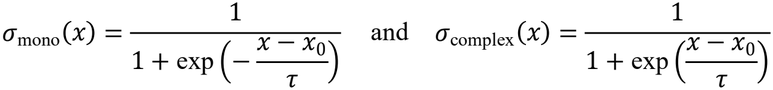

The reference thresholds were set to SASA_mono,0_ = 100 Å^2^, SASA_complex,0_ = 50 Å^2^, *θ*_mono,0_ = 30°, *θ*_complex,0_ = 15°, RMSD_mono,0_ = 2.0 Å, and RMSD_complex,0_ = 1.0 Å. Unbound- and bound-state soft scores were averaged within each descriptor category to obtain three composite objective scores representing solvent accessibility (*S*_SASA_), torsional geometry (*S*_dihedral_), and conformational variability (*S*_RMSD_):

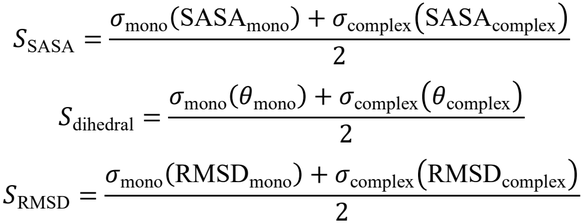

To identify favorable incorporation sites without assigning heuristic weights across the three structural dimensions, candidates were ranked via Pareto non-dominated sorting over the composite score vector ***s*** = (*S*_SASA_, *S*_dihedral_, *S*_RMSD_). Candidate a Pareto-dominates candidate b (***s****_a_* ≻***s****_b_*) if and only if:

∀*m* ∈ {SASA, dihedral, RMSD}, *S_m,a_* ≥ *S_m,b_* and ∃*m* ∈ {SASA, dihedral, RMSD}, *S_m,a_* > *S_m,b_* Candidates belonging to the first Pareto front (*P*_1_ = {*i* ∈ C: ∄ *j* ∈ C such that ***s****_j_*≻ ***s****_i_*}, where C denotes the candidate pool) were retained as non-dominated designs for downstream filtering and experimental validation.

### TICT_GNN model training and candidate ranking

Binder variant predictions were generated using a structure-embedding-informed graph neural network approach. For each binder variant, we provided as input a single representation and a pair representation derived from the corresponding structure prediction model. The single representation was used as node features, whereas the pair representation was used as edge features. For a given binder with length *N*, we define the single representation as *S* = (*S*_1_, …, *S_N_*) ∈ ℝ*^N^*^×*d*^*_s_*, and the pair representation as *P* ∈ ℝ*^N^*^×^*^N^*^×*d*^*_p_*, where *d_s_* and *d_p_* denote the dimensions of the single and pair embeddings, respectively.

For each binder variant, we constructed a directed sparse graph *G* = (*V*, *E*) from the pair representation. Each residue or structure token was represented as a node. To preserve local sequence connectivity, edges were first added between position *i* and positions *i* ± 1 and *i* ± 2 when these positions were within the sequence boundaries. To incorporate non-local structural relationships, we then calculated the L2 norm of each pair embedding vector *P_ij_* and selected the top *k* non-local neighbors for each node, excluding self-edges and local sequence-neighbor edges. Unless otherwise specified, *k* = 8. For an edge from node *i* to node *j*, the corresponding edge feature was defined as *e_ij_* = *P_ij_*.

The resulting graph was used as input to TICT_GNN. Node and edge features were first linearly projected into a shared hidden dimension. TICT_GNN then applied edge-conditioned graph convolution layers with attention-based message passing. For each directed edge, a message was computed from the concatenation of the source-node representation and the corresponding edge feature. An attention score was computed from the target-node representation, source-node representation, and edge feature, and attention weights were normalized over incoming edges for each target node. The node update at each graph convolution layer was defined as:

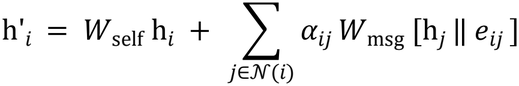

where h*_i_* and h*_j_* are the target- and source-node representations, e*_ij_* is the edge feature, *α_ij_* is the normalized attention weight, and [h*_j_* ‖ *e_ij_*] denotes concatenation. The updated node representations were passed through dropout, layer normalization, and ReLU activation. After two graph convolution layers, an attention pooling layer was applied across all nodes to generate a graph-level representation, which was then passed to a multilayer perceptron to predict the fluorescence response of the binder variant.

Models were trained using five-fold cross-validation. For each fold, the model was optimized using mean squared error loss with the AdamW optimizer. We used a learning rate of 1 × 10^−4^, weight decay of 1 × 10^−3^, hidden dimension of 256, two graph convolution layers, dropout of 0.3, batch size of 1 and gradient clipping with a maximum norm of 1.0. Training was performed for up to 200 epochs with early stopping patience of 50 epochs. For each fold, the checkpoint with the highest validation Spearman correlation was retained.

For candidate ranking, we loaded the five fold-specific checkpoints and generated predictions for each candidate binder graph. The final TICT_GNN score was calculated as the mean prediction across the five fold models, and the prediction standard deviation was used to estimate ensemble variability. Candidates were ranked in descending order according to their mean TICT_GNN score. In the CHD application, binder candidates were represented using Boltz-2 single and pair embeddings. In the NTD application, binder candidates were represented using AlphaFold3 monomer single and pair embeddings. The same graph construction procedure, TICT_GNN architecture, training strategy, and ensemble ranking approach were used across applications.

### Plasmid construction

Genes encoding the designed binders and NTD were synthesized and cloned into pET-22b(+) by General Biosystems Corp., Ltd. The coding sequences of SHP2-E76K and TOM20_30-145_ were amplified from cDNA derived from human cells and cloned into pET-22b(+) via Gibson assembly(TransGen, cat. no. CU202-02). Truncated SHP2 domain constructs, including N-SH2-WT (residues 1-106), N-SH2-E76K (residues 1-106), C-SH2-PTP (residues 107-593), and the isolated PTP domain (residues 216-593), were similarly subcloned into pET-22b(+). For mammalian expression, the coding sequences of full-length PD-L1 and the PD-L1 extracellular domain (ECD) were amplified from human cDNA and cloned into pcDNA3.1 using Gibson assembly for live-cell confocal imaging and recombinant protein production, respectively. All constructs were verified by Sanger sequencing, and endotoxin-free plasmids for mammalian transfection were prepared using a commercial maxiprep kit (TransGen, cat.no. EM123-01).

### Protein expression and purification

Each binder construct was co-transformed with the G1-PylRS-CC9 plasmid into *Escherichia coli* BL21(DE3). Plasmids encoding the target proteins were separately transformed into BL21(DE3). Transformants were selected overnight on LB agar containing the appropriate antibiotics.

Selected colonies were cultured in 2×YT medium containing the appropriate antibiotics at 37 °C for 8-10 h. Starter cultures were diluted 1:50-1:100 into fresh 2×YT medium and grown at 37 °C until OD_600_ reached approximately 0.6. Protein expression was induced with 0.2 mM IPTG. For expression of the PAPd-containing binders, PAPd was added at induction to a final concentration of 0.7 mM. Unless otherwise indicated, proteins were expressed at 25 °C for 14-16 h. GST-TEV-TOM20_30-145_, SHP2-E76K and the truncated SHP2 constructs were expressed at 18 °C for the same duration.

Wet cell pellets were resuspended in lysis buffer containing 20 mM Tris-HCl, pH 8.0, and 500 mM NaCl at 9 ml per gram of cell pellet. TieChui™ E. coli Lysis Buffer was then added at 1 ml per gram of cell pellet. Suspensions were incubated at 4 °C for 20 min and centrifuged at 10,000 × g for 15 min at 4 °C.

Clarified lysates were applied to gravity-flow columns containing Ni-NTA resin (TransGen Biotech) and incubated for 1 h. The resin was washed with 20 mM Tris-HCl, pH 8.0, 500 mM NaCl and 20 mM imidazole. Proteins were eluted with 20 mM Tris-HCl, pH 7.4, 500 mM NaCl and 250 mM imidazole. Purified proteins were concentrated and buffer-exchanged into PBS or the appropriate buffer by centrifugal ultrafiltration. Protein concentrations were determined using a BCA assay (Thermo Fisher Scientific). Purified proteins were stored at 4 °C for short-term use.

For the PD-L1 protein used for in vitro validation of the PD-L1 binder, a construct comprising the IL-2 signal peptide, the PD-L1 extracellular domain and a C-terminal His tag was expressed using the Harvest^TM^ 293F expression system according to the manufacturer’s instructions (Shanghai OPM Biosciences Co., Ltd.). Following expression, the cell culture was centrifuged, and the clarified supernatant was collected and incubated with Ni-NTA resin. The protein was then purified using the same procedures described above.

### In vitro fluorescence measurements

In vitro fluorescence measurements were performed using a Synergy H1 microplate reader (BioTek). Unless otherwise indicated, binders at a final concentration of 10 μM were mixed with the indicated concentrations of their corresponding targets in buffer to a final volume of 100 μl per well. After incubation at room temperature for 15 min, fluorescence was measured at excitation and emission wavelengths of 410 and 490 nm, respectively, with the gain set to 120. Concentration–response curves were fitted using four-parameter logistic nonlinear regression with a variable slope.

### DNA annealing and dsDNA fluorescence assays

Single-stranded DNA oligonucleotides containing the NF-κB consensus sequence (5’-GGGACTTTCC-3’) were synthesized by GeneWiz. Complementary strands were mixed at an equimolar ratio in PBS, and annealed in a thermal cycler using a slow gradient-cooling protocol (95 °C for 5 min, cooling to 85 °C at 2 °C s⁻¹, followed by slow cooling to 25 °C at 0.1 °C s⁻¹). Fluorescence titrations with 0339-Thr41PAPd were performed in PBS under the same plate-reader settings described above.

### SHP2 allosteric inhibitor and competition assays

Stock solutions of SHP099 and C5 were prepared in DMSO at 10 mM, 1 mM, and 100 μM. For inhibitor response titrations, the PAPd-containing SHP2 binder (5 μM) was mixed with SHP2-E76K (20 μM) in PBS, followed by the addition of SHP099 or C5 to the indicated final concentrations. Parallel vehicle-control samples supplemented with an equal volume of DMSO were prepared for each concentration group. After incubation at room temperature for 15 min, fluorescence intensity was recorded at excitation and emission wavelengths of 410 and 490 nm, respectively. For domain competition assays, the PAPd-containing SHP2 binder (10 μM) was mixed with C-SH2-PTP (10 μM) in PBS. Isolated N-SH2-WT or N-SH2-E76K was titrated into the mixture prior to fluorescence readout.

### Binder affinity analysis

The PD-L1 binder contained a sortase-recognition sequence between the binder domain and its C-terminal His tag. The purified PD-L1 binder was site-specifically biotinylated through sortase-mediated ligation with amino-PEG-biotin. All other binders were randomly biotinylated through NHS-PEG-biotin. Excess biotin was removed by centrifugal ultrafiltration. All biotinylated binders were subsequently immobilized on streptavidin (SA) biosensors for BLI measurements.

BLI measurements were performed using an Octet R8 instrument at 25 °C with agitation at 1,000 rpm. SA biosensors were hydrated in PBS-T for 10 min before functionalization. Biotinylated binders were diluted to 0.05-0.1 mg ml^-1^ in PBS-T and immobilized individually on the SA biosensors. For measurements of NTD binding, 17-100-Met21PAPd and 6-100-Ala83PAPd were immobilized separately. The biosensors were subsequently exposed to NTD in twofold serial dilutions starting from 10 μM for 17-100-Met21PAPd and from 20 μM for 6-100-Ala83PAPd. The TOM20 binder was immobilized and exposed to TOM20_30-145_ in twofold serial dilutions from 0.625 μM to 10 μM. For measurements of PD-L1 and SHP2 binding, the PD-L1 and SHP2 binders were immobilized and exposed to the corresponding target protein at the concentrations of 0.3125, 0.625, 1.25, 2.5, 5 and 10 μM. Association and dissociation were monitored for both 90s each. Data were processed using Octet BLI Analysis 12.2.

The binding affinities of the two binders for CHD were measured by surface plasmon resonance, using a Polariton S-Class^®^ plus SPR instrument (Polariton Life Technologies Ltd., China). The binder protein was immobilized on the sensor chip via amine coupling after dilution to a final concentration of 0.05 mg ml^-1^ in acetate buffer (pH 5.5 for 2192-Thr68PAPd, pH 5.0 for 4544-Ile118PAPd). CHD was injected in six twofold serial dilutions starting from 50 μM for 2192-Thr68PAPd or 25 μM for 4544-Ile118PAPd, and K_D_ values were determined using a 1:1 steady-state affinity model.

### Crystallization and structure determination

Purified 17-100-Met21PAPd-TEV-His, 6-100-Ala83PAPd-TEV-His, and N-His-TEV-NTD were concentrated and buffer-exchanged into 20 mM Tris-HCl (pH 8.0) and 100 mM NaCl by centrifugal ultrafiltration. The 6×His tags were removed by incubation with TEV protease at 25 °C overnight, and the mixtures were passed through Ni-NTA columns to isolate tag-free proteins. Prior to crystallization, tag-free PAPd variants were concentrated to 13 mg ml^-1^ (17-100-Met21PAPd) and 8 mg ml^-1^ (6-100-Ala83PAPd), and each was mixed with 1 molar equivalent of NTD.

Initial crystallization screening was performed at 16 °C by sitting-drop vapor diffusion, mixing 0.3 μl of protein sample with 0.3 μl of reservoir solution. After optimization, crystals of the 17-100-Met21PAPd–NTD complex were obtained in 0.1 M HEPES (pH 7.86), 20% (w/v) PEG 4000, and 14.1% (v/v) isopropanol. Crystals of 6-100-Ala83PAPd (crystallized in its unbound form from the mixture) were obtained in 0.1 M Tris-HCl (pH 8.5), 100 mM MgCl₂, 20% (w/v) PEG 8000, and 15.5% (v/v) PEG 400.

For cryoprotection, crystals were briefly dipped into a mixture of reservoir solution and glycerol (1:3, v/v; final concentration 75% [v/v] glycerol) and flash-cooled directly in a 100 K nitrogen stream for diffraction testing and data collection. X-ray diffraction data were collected at 100 K on beamline ID02 at the High Energy Photon Source (HEPS) using a BPIX40-6M detector. Diffraction images were indexed and integrated with XDS, and scaled and merged using Pointless and Aimless in the CCP4 suite. The structures were determined by molecular replacement using Phaser in CCP4 with AlphaFold3-predicted models as search templates: the individual components (17-100-Met21 and NTD) were searched sequentially for the 17-100-Met21PAPd–NTD complex, whereas the predicted 6-100-Ala83 binder model was used to locate two copies in the asymmetric unit for 6-100-Ala83PAPd. The model and geometric restraints for the non-canonical amino acid PAPd were generated using Ligand Builder in Coot (version 0.9.6). Iterative model building and refinement were performed using Coot and Refmac5, respectively. Data-collection and refinement statistics are provided in Supplementary Tables 1 and 2. The atomic coordinates and structure factors have been deposited in the Protein Data Bank under accession codes 48YJ and 48YI.

### PD-L1 cell imaging and flow cytometry

HEK293T cells were seeded in confocal dishes one day before transfection. The following day, cells in the indicated groups were transfected with pcDNA3.1-PD-L1 using polyethyleneimine (PEI). At 6 h after transfection, the medium was replaced with fresh DMEM. Two days after transfection, cells were incubated on ice for 30 min with a fluorescently labeled anti-PD-L1 antibody (Proteintech, cat. no. CL647-98062) to label cell-surface PD-L1, followed by two washes with DMEM. Where indicated, the PAPd-containing binder was added at a final concentration of 20 μM, and cells were imaged without subsequent washing. Images were acquired using a Leica STELLARIS 8 confocal microscope equipped with a 63×/1.40 NA oil-immersion objective. PAPd and antibody-associated fluorescence were sequentially excited at 405 and 638 nm, with emission collected at 450–550 and 650–700 nm, respectively. Images were analyzed using Leica LAS X software.

HEK293T cells transfected with pcDNA3.1-PD-L1 as described above were harvested by trypsinization two days post-transfection and resuspended in fresh DMEM. Cells were stained on ice for 30 min with the fluorescently labeled anti-PD-L1 antibody (Proteintech, cat. no. CL647-98062; 1:20 dilution in DMEM), washed twice with DMEM, and incubated with the PAPd-containing PD-L1 binder at final concentrations of 0, 5, 10, or 20 μM without subsequent washing. Samples were analyzed on a CytoFLEX LX flow cytometer (Beckman Coulter), recording PAPd fluorescence in the V525-A channel and anti-PD-L1 fluorescence in the R660-A channel. Data were processed and analyzed using FlowJo software.

## Acknowledgements

This work was financially supported by the National Natural Science Foundation of China (22637002 to T.L., 22625404 and U26A20358 to X.L. and 22607014 to W.Z.), Beijing Natural Science Foundation (Z250009 to T.L.), The Lingang Laboratory Grant (LGL-2615-01 to T.L.). We thank H. Jia for assistance with protein crystallization, C. Zhang and Z. She for collecting X-ray diffraction data. We thank J. Wang for technical assistance with SPR and BLI analysis at the State Key Laboratory of Natural and Biomimetic Drugs. We thank X. Wang for providing SHP2 allosteric inhibitor-C5. We also thank the ID02-Microfocusing X-Ray Protein Crystallography Beamline (https://cstr.cn/31138.02.HEPS.ID02) for providing technical support and assistance in X-ray data collection, Shanghai Synchrotron Radiation Facility of BL02U1 (https://cstr.cn/31124.02.SSRF.BL02U1) for the assistance with X-ray data collection. We also thank the High-Performance Computing Cluster of the Al for Drug Discovery Platform at Peking University.

## Author contributions

T.L., Y.J., Y.S. and W.Z. conceived the project. T.L., S.Z. and X.L. supervised the study.

Y.S. designed the workflow and developed GNN-based active learning procedure with W.X. and Y.H. Most of the experiments were designed by Y.J., Y.S. and W.Z. Y.J. and W.Z. performed most of the experiments. J.Z. contributed to PD-L1 ECD plasmid construction and protein expression and purification, Y.L. contributed to the generation of the SHP2 binder. Y.J., Y.S., W.Z., W.X. and T.L. wrote the paper.

## Data and code availability

The authors declare that the main data supporting the findings of this study are available within this Article and its Supplementary Information. The atomic coordinates and structure factors for the crystal structures of 6-100-Ala83PAPd and the 17-100-Met21PAPd-NTD complex have been deposited in the Protein Data Bank under accession codes 48YI and 48YJ, respectively. Source data are provided with this paper. All codes is available on GitHub at https://github.com/YeyuSu/TICT-binder-Toolkit.

## Competing interests

The authors declare no competing interests.

## Notes

### Competing Interest Statement

The authors have declared no competing interest.

