## Supplementary Files for "*De novo* design of target-activated fluorogenic proteins with an expanded amino acid alphabet"

**Supplementary Information**

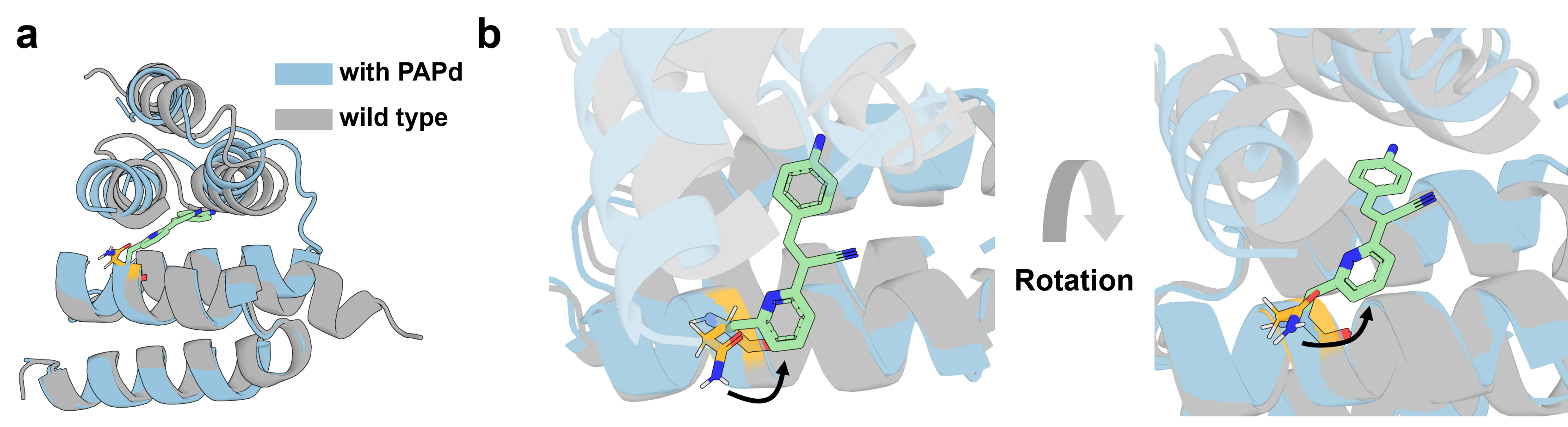

**Supplementary Fig. 1| Comparison of Z_spa_-N28PAPd-affibody complex and NMR structure. a, Structural superposition of the predicted Z_spa_-N28PAPd-affibody complex (blue) and the wild-type NMR structure (grey). The native Asn28 residue and substituted PAPd are highlighted in orange and green, respectively. b, Close-up views of the substitution site from two orientations, illustrating the altered side-chain positioning. Whereas the native Asn28 side chain points away from the binding interface, PAPd extends towards the interface in the predicted complex, suggesting local structural rearrangement following substitution.**

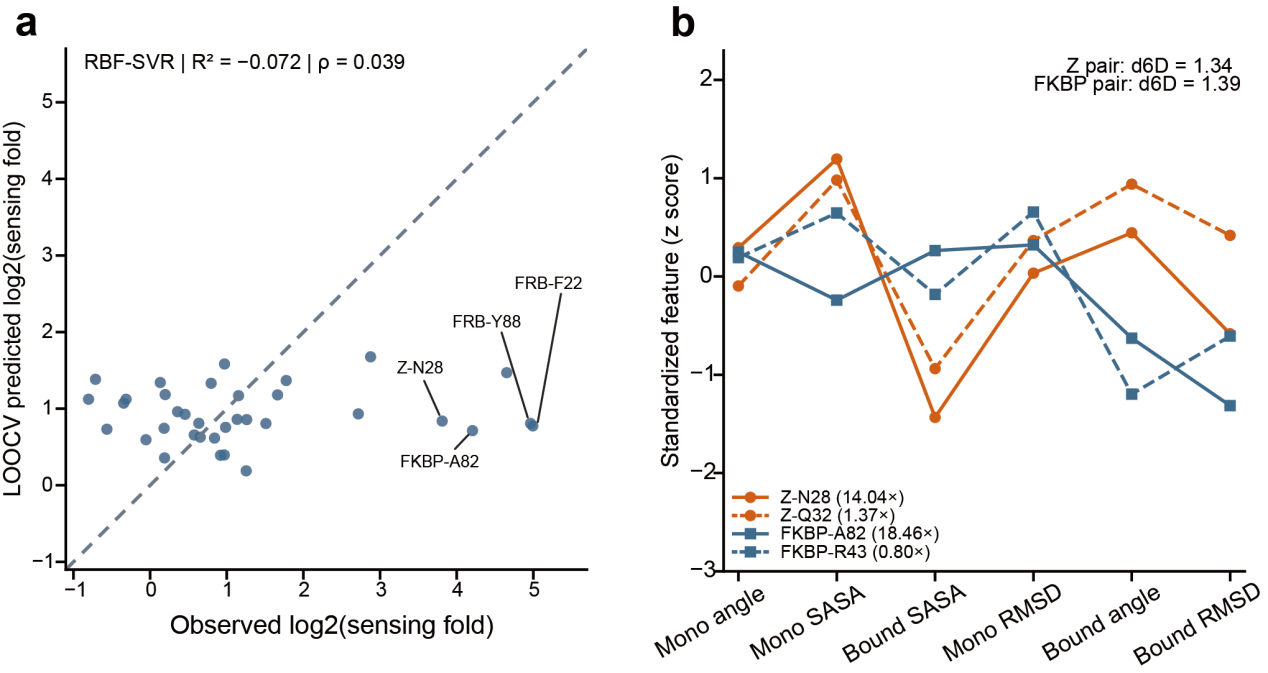

**Supplementary Fig. 2 | Continuous regression performance and standardized six-dimensional structural feature profiles across model PPI interfaces. a, Leave-one-out cross-validation (LOOCV) of RBF-SVR predicting** $\text{log}_{\text{2}}\text{(}\text{sensing}\text{ }\text{fold}\text{)}$ **from modeled structural descriptors across all 35 interface variants (**$\text{R}^{\text{2}}\text{= -0.072}$**, Spearman's ρ = 0.039). The dashed grey line denotes parity, and representative strong responders (Z-N28, FKBP-A82, FRB-Y88, and FRB-F22) are labeled. b, Standardized feature profiles (z-scores) across six structural parameters (Mono angle, Mono SASA, Bound SASA, Mono RMSD, Bound angle, and Bound RMSD) comparing representative high-response variants (solid lines) with low-response controls (dashed lines) within the same protein scaffolds: Z_spa_ (Z-N28, 14.04× versus Z-Q32, 1.37×; six-dimensional Euclidean distance d_6D_ = 1.34) and FKBP (FKBP-A82, 18.46× compared with FKBP-R43, 0.80×; d_6D_ = 1.39).**

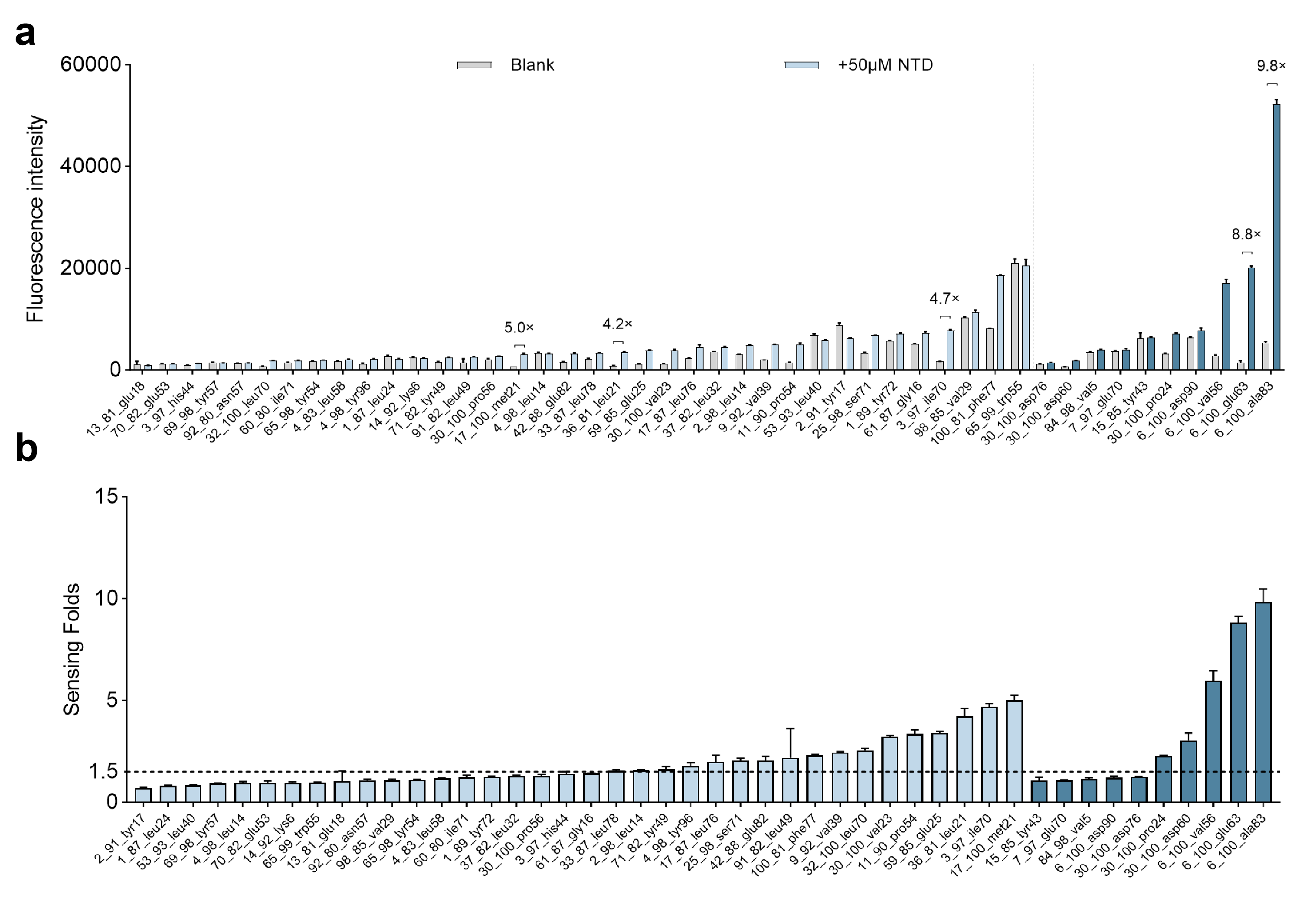

**Supplementary Fig. 3| Zero-shot screening and data-guided optimization of NTD responsive binders. a, Fluorescence intensities of PAPd-containing binders in the absence (grey) or presence (blue) of 50 μM NTD. Light-blue bars represent initial zero-shot designs, whereas dark-blue bars represent binders tested after one round of optimization guided by the initial experimental data. b, Corresponding sensing folds ranked within each design round. The dashed line indicates a 1.5-fold fluorescence response threshold. Data in a,b are presented as mean ± s.d. from three replicates.**

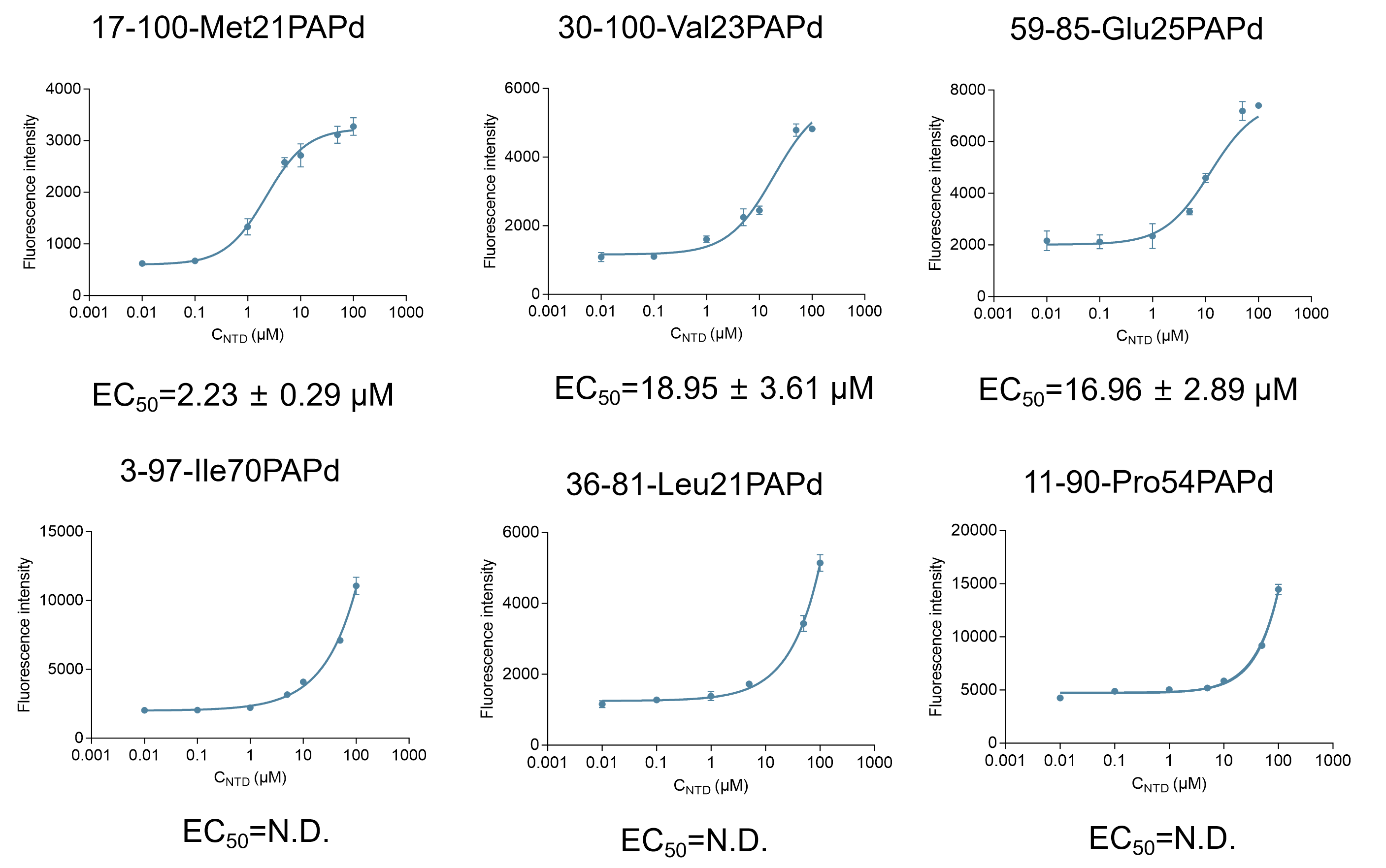

**Supplementary Fig. 4 | Concentration-dependent fluorescence responses of representative SARS-CoV-2 NTD sensors in first round test.** Fluorescence titration curves of selected PAPd-containing binders in response to increasing concentrations of SARS-CoV-2 NTD. EC₅₀ values are indicated for variants with reliably fitted dose-response curves. N.D., not determined due to incomplete titration up to 100 μM NTD. Data are presented as mean ± s.d. from *n* = 3 experimental replicates.

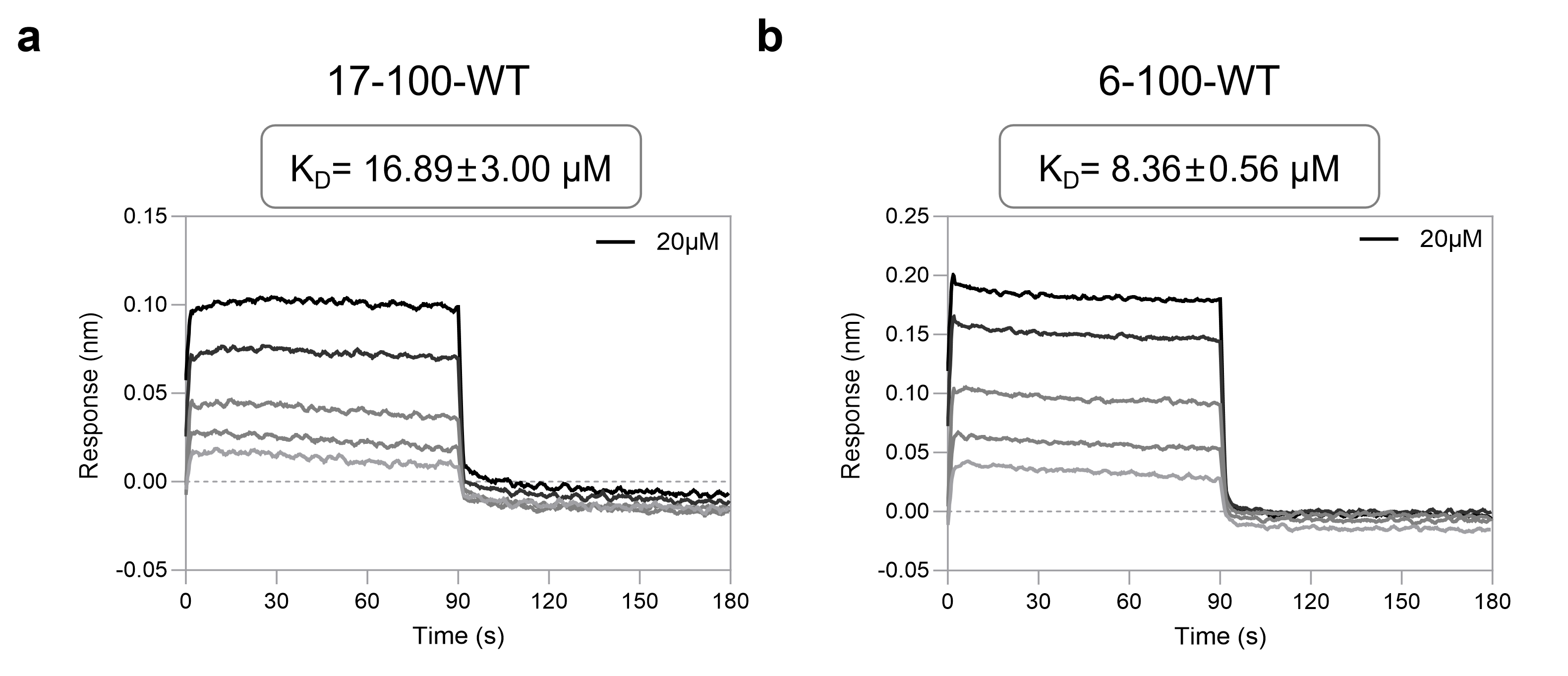

**Supplementary Fig. 5 | BLI binding analysis of unmodified wild-type NTD binders.** **a, b, BLI sensorgrams showing the interaction of unmodified 17-100-WT (a) and 6-100-WT (b) with NTD across twofold serial dilutions starting from 20 μM. Data were fitted using a 1:1 binding model, yielding apparent dissociation constants as shown.**

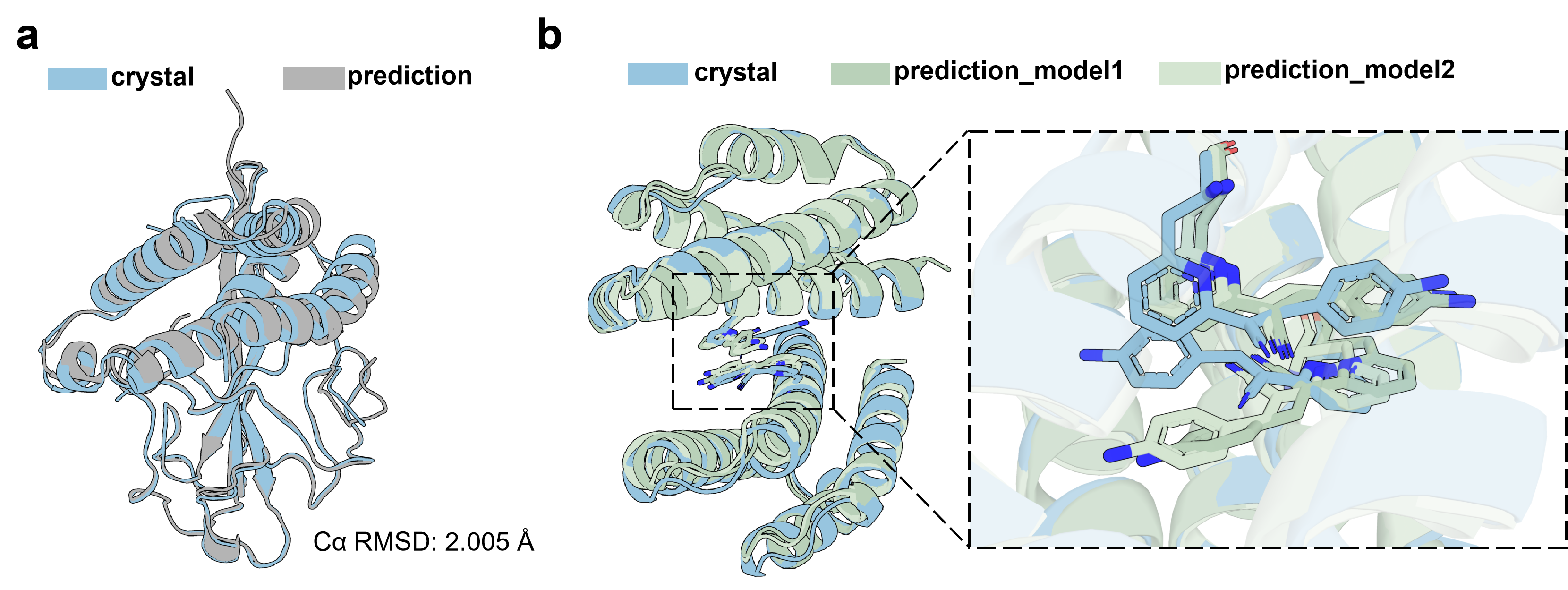

**Supplementary Fig. 6 | Structural comparison of crystal structures and predicted models for SARS-CoV-2 NTD binders. a, Structural** superposition **of the crystal structure of the 17-100-Met21PAPd complex (PDB: 48YJ, blue) onto the predicted model (grey), showing an overall Cα RMSD of 2.005** Å across 229 aligned residues (excluding disordered terminal residues of NTD unresolved in the electron density map). **b, Structural superposition of the crystal structure (PDB: 48YI, blue) and two predicted models (dark and light green) of the 6-100-Ala83PAPd binder. The crystal structure contains two binder molecules in the asymmetric unit. Their relative arrangement was constrained during structure prediction to facilitate comparison of PAPd conformations. The enlarged view shows similar PAPd orientations between the crystal structure and predicted models.**

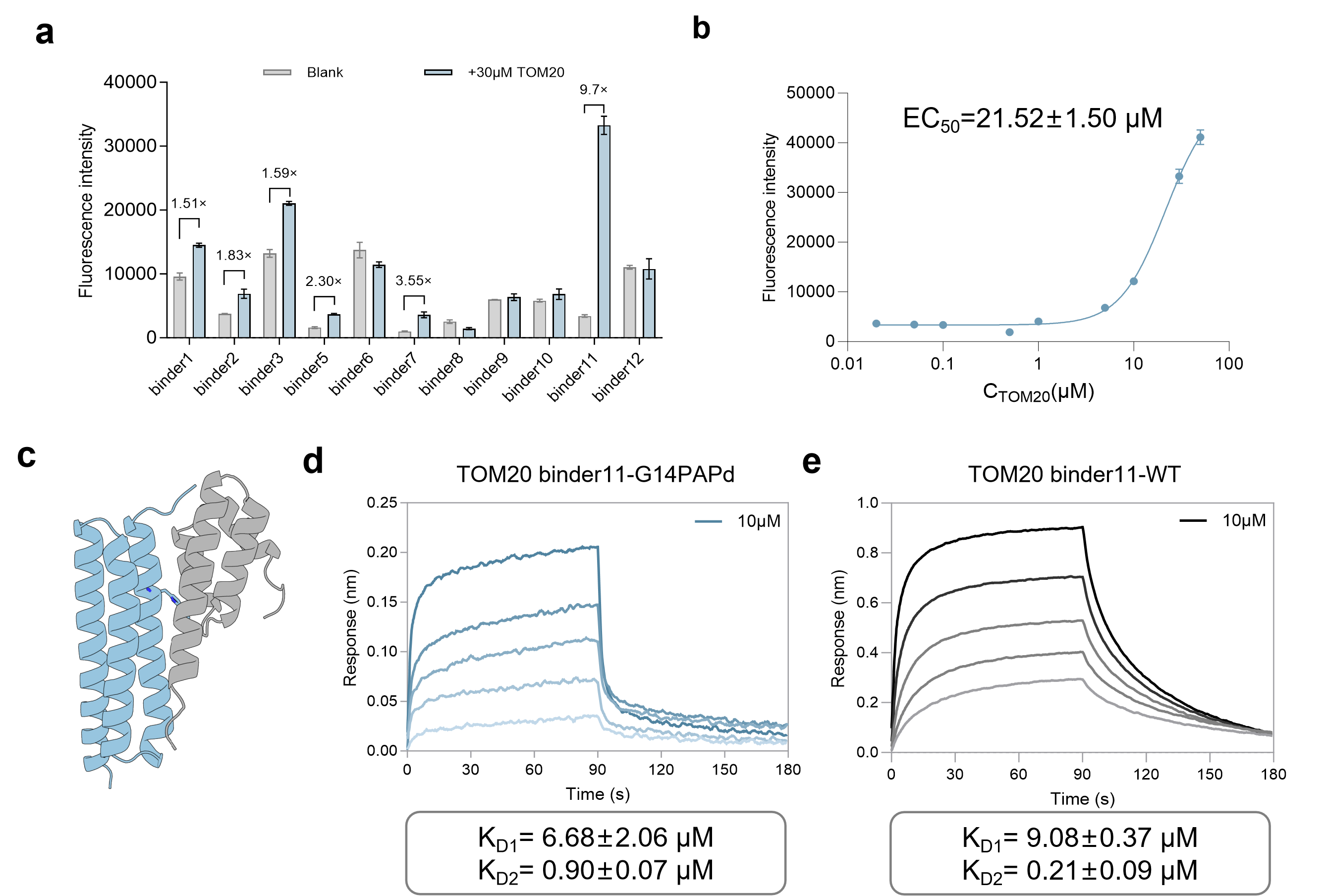

**Supplementary Fig. 7 | Zero-shot screening of TOM20 binder and in vitro evaluation. a, Six of eleven tested zero-shot-designed TOM20 binder showed ≥1.5-fold fluorescence activation with TOM20. b, Concentration-dependent fluorescence response of the PAPd-containing binder to TOM20. c, Predicted complex structure of binder11 and TOM20_30-145_. At 30** μ**M TOM20, binder11 exhibited a 9.7-fold fluorescence increase, reaching 11.31-fold activation at 50 μM. d-e, BLI analysis of TOM20 binder11-Gly14PAPd and WT, fitted using a 2:1 binding model, yielding apparent dissociation constants shown in the figure. Data in a,b are presented as mean ± s.d. from three replicates.**

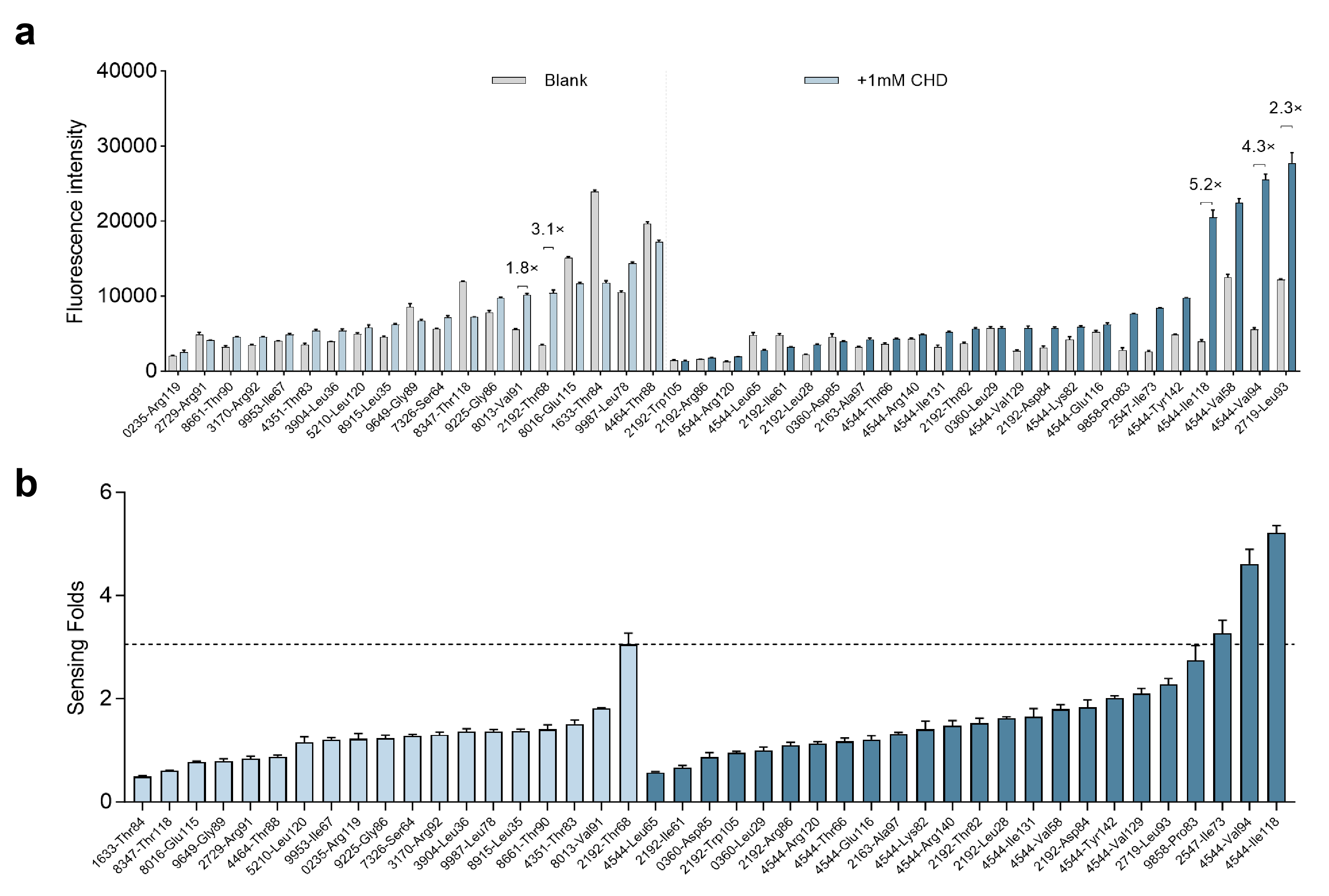

**Supplementary Fig. 8 | Zero-shot screening and data-guided optimization of CHD responsive binders. a, Fluorescence intensities of PAPd-containing binders in the absence (grey) or presence (blue) of 1 mM CHD. Light-blue bars represent initial zero-shot designs, whereas dark-blue bars represent binders tested after one round of optimization guided by the initial experimental data. b, Corresponding sensing folds ranked within each design round. The dashed line indicates the sensing folds of 2192-Thr68PAPd. Data in a, b are presented as mean ± s.d. from three replicates.**

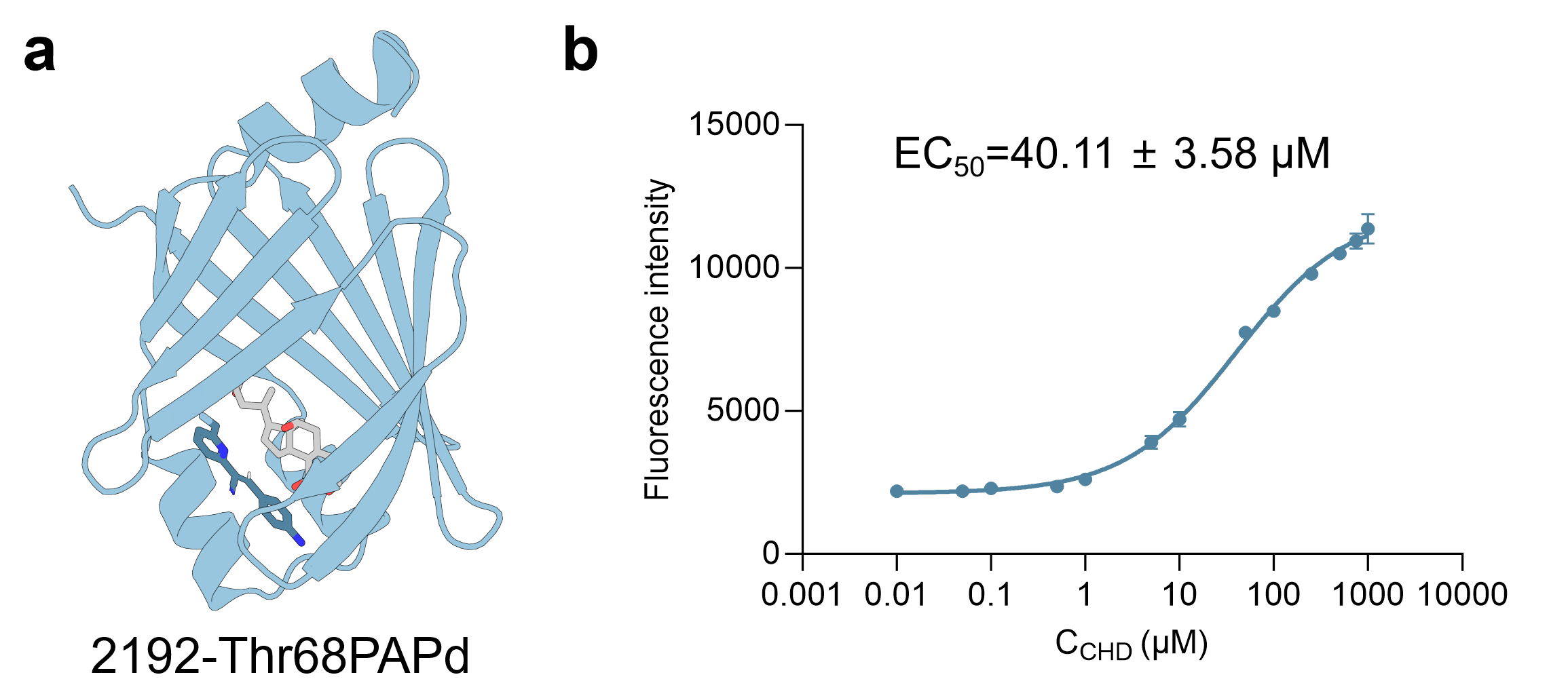

**Supplementary Fig. 9 | Predicted structure of CHD sensor 2192-Thr68PAPd and in vitro evaluation. a,** Predicted structure of the CHD sensor 2192-Thr68PAPd. **b,** Fluorescence titration of 2192-Thr68PAPd (10 μM) with CHD. Data in **b** are presented as mean ± s.d. from three replicates.

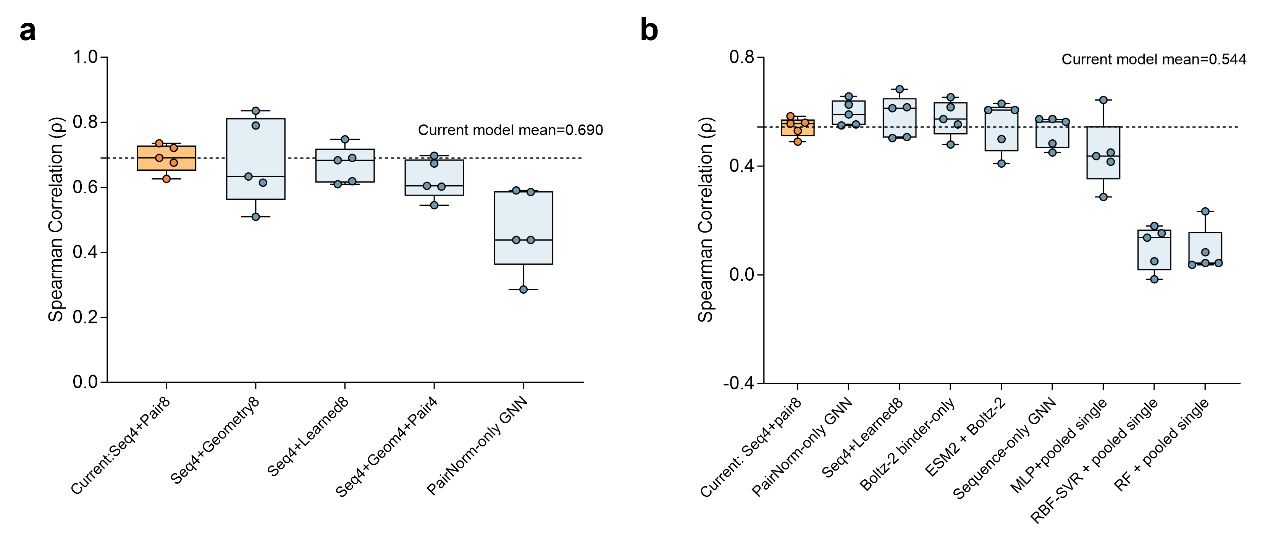

**Supplementary Fig. 10**| **Extended feature ablation and architecture benchmarks for GNN-guided optimization across NTD and CHD datasets. a, Additional pairwise feature ablation benchmarks on the first-round NTD dataset, comparing the deployed GNN model (Current: Seq4+Pair8, corresponding to Proposed GNN in Fig. 3c; dashed line, mean ρ= 0.690) against alternative edge-feature parameterizations (Seq4+Geometry8, Seq4+Learned8, Seq4+Geom4+Pair4, and PairNorm-only GNN). b, Architecture and feature ablation benchmarks on the first-round CHD dataset, comparing the deployed model (Current: Seq4+Pair8; dashed line, mean ρ= 0.544) against graph ablations (PairNorm-only GNN, Seq4+Learned8, Boltz-2 binder-only, ESM-2 + Boltz-2, and Sequence-only GNN) and non-graph machine-learning baselines (MLP + pooled single, RBF-SVR + pooled single, and RF + pooled single). Each dot represents the mean five-fold cross-validation Spearman rank correlation (ρ) from one of five independent random seeds; box plots indicate the median (center line), interquartile range (box), and full data range (whiskers).**

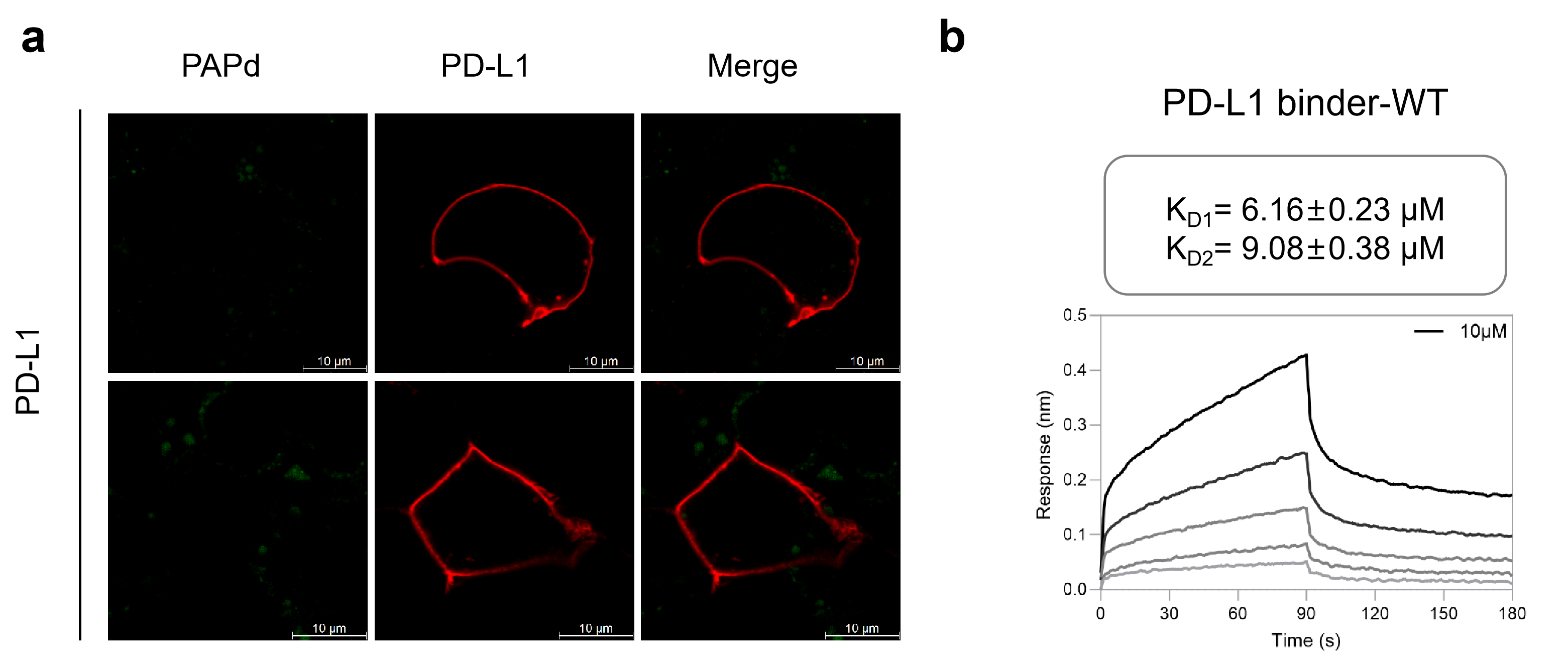

**Supplementary Fig. 11 | Control experiments for PD-L1 confocal imaging and BLI analysis. a, Representative confocal images of PD-L1-positive cells in the absence of PAPd-containing binder, showing PAPd fluorescence (green), PD-L1 staining (red) and merged channels. Scale bars, 10 μm. b, BLI results of the PD-L1 binder WT binding to PD-L1. Data were fitted using a 2:1 binding model.**

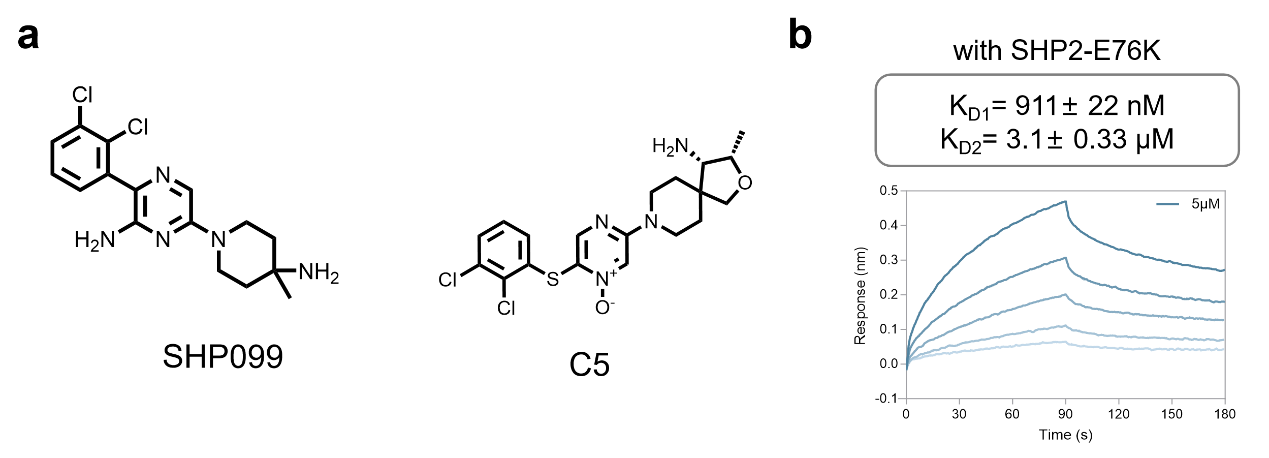

**Supplementary Fig. 12 | Structure of SHP2 allosteric inhibitor and binding affinity. a, Chemical structure of SHP2 allosteric inhibitors SHP099 and C5. b, BLI results of PAPd-containing SHP2 binder interacting with SHP2-E76K, fitted using a 2:1 binding model.**

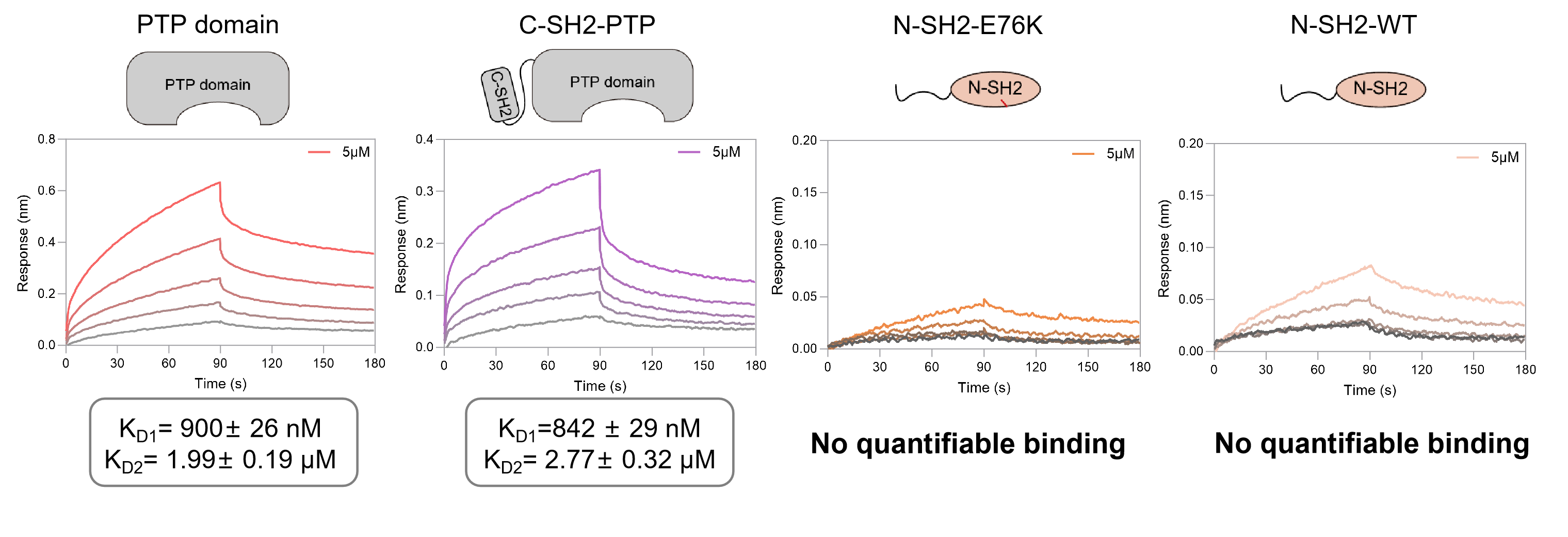

**Supplementary Fig. 13 | Domain-resolved binding characterization of the SHP2 binder. BLI analysis showing the interactions of the SHP2 binder with the isolated PTP domain, C-SH2-PTP fragment, and N-SH2 domains of wild-type and the E76K mutant. Sensorgrams for the PTP domain and C-SH2-PTP fragment were fitted using a 2:1 binding model, yielding apparent dissociation constants showed in figure. No quantifiable binding was observed for either N-SH2 construct under the tested conditions.**

**Supplementary Table1: Crystal data of 17-100-Met21PAPd and NTD complex**

| Data processing |  |
| --- | --- |
| Resolution range (Å) | 42.76-2.75 (2.90-2.75) |
| Space group | I222 |
| Unit cell | a=74.45, b=76.12, c=85.52,  *α*=90.00, *β*=90.00, *γ*=90.00 |
| Unique reflections | 6583 (936) |
| Completeness (%) | 100.0 (100.0) |
| Mean ((I)/sigma(I)) | 11.6 (4.4) |
| Mn(I) half-set correlation CC(1/2) | 0.950 (0.541) |
| Multiplicity | 10.9(9.1) |
| R-merge | 0.144 (0.512) |
| R-meas | 0.159(0.594) |
| Refinement statistics |  |
| Resolution range (Å) | 42.795-2.75 |
| Number of reflections | 6587 |
| Rfactor (%) | 23.7 |
| Rfree (%) | 28.6 |
| Residues | 229 |
| Number of protein/solvent atoms | 1873/13 |
| Average B-factor (Å2) | 63.0 |
| r.m.s.d. bond lengths (Å) | 0.0062 |
| r.m.s.d. bond Angle (°) | 1.1558 |
| Ramachandran plot |  |
| Residues in most favoured regions (%) | 97.33 |
| Residues in additional allowed regions (%) | 2.67 |
| Residues in disallowed regions (%) | 0.00 |

**Supplementary Table2: Crystal data of 6-100-Ala83PAPd**

| Data processing |  |
| --- | --- |
| Resolution range (Å) | 40.16-2.10 (2.16-2.10) |
| Space group | P1211 |
| Unit cell | a=30.56, b=49.34, c=69.42,  α=90.00, β=95.36, γ=90.00 |
| Unique reflections | 12140 (980) |
| Completeness (%) | 99.8 (98.4) |
| Mean ((I)/sigma(I)) | 13.8 (3.1) |
| Mn(I) half-set correlation CC(1/2) | 0.998 (0.837) |
| Multiplicity | 6.4(5.3) |
| R-merge | 0.083 (0.481) |
| R-meas | 0.099(0.596) |
| Refinement statistics |  |
| Resolution range (Å) | 40.189-2.10 |
| Number of reflections | 12162 |
| Rfactor (%) | 18.4 |
| Rfree (%) | 23.4 |
| Residues | 194 |
| Number of protein/solvent atoms | 1605/105 |
| Average B-factor (Å2) | 39.0 |
| r.m.s.d. bond lengths (Å) | 0.0083 |
| r.m.s.d. bond Angle (°) | 1.4695 |
| Ramachandran plot |  |
| Residues in most favoured regions (%) | 98.94 |
| Residues in additional allowed regions (%) | 1.06 |
| Residues in disallowed regions (%) | 0.00 |

**Supplementary table3: Selected binder sequences**

| name | sequence |
| --- | --- |
| 17-100-Met21PAPd | MSIEELILEVWEKLKPLLEE(PAPd)KKTLSEEDIRDYMRELLDAYFGKYFFENNPEVKDQNLSEDEVRELMLKFMEEQVKDLPEEIKKKYEELMKYYYPLRKEP |
| 6-100-Ala83PAPd | MSALEAVKKRIVETAKEVLELLKTIDSPLKEEIESFLKNWEKMPLDEALERLDELIVRLGKEIEAMEAAGTPQEVIDKYREVL(PAPd)KLNQLYDEAAFAYDLET |
| 2192-Thr68PAPd | MSEREKALVEKFVGTWKLVSSEGFEEFLAALGVSEEERARAAKEKPTVTISKDGDKITVTITTSGKN(PAPd)TITFVIGEEFEETTGDGRKVKSILTLDGDKLVLTQKWDGKTTTRVLELKDGKLIQTLTFGDAVATRVYERVE |
| 4544-Ile118PAPd | MSSLELANKFVGTWKLVSAENLEEYLKALGVSEEEIEKAAAEKPTVTITVDGNVVTVTVTSSYKNLTNTFTVPEIGEELVEEKTVTTIDGTVKKVKVTVKIEGDELVITNEWDGKSET(PAPd)KRKLEGDKLIVTIEVDGVVATRVYERV |
| 0339-Thr41PAPd | MGRPPRKRVKWTVERLKKMLEMILEGKTIAEIAKELGVKVE(PAPd)VRSRLYRLNIPLNGEKPVISEEVANEILEMHEAGLTIKEIGEKMKG |
| Tom20-binder11-Gly14PAPd | MWKWTDEQRLSLYT(PAPd)VLDVMVQEFKDTLEANKDSWSDEEIKEFAETYIKIVKEFGEKVAKTLNPEESERLRKKIEEAVKEIENYAKKLIEEKKKKP |
| PD-L1 binder-Val81PAPd | MGEAALKAAVAHAENAFAMIRLYLKEFFSDNPVSQEILKIIDEAEEKAKTADDKEKLEIYRETMKKIIEILDKHEQTPRMK(PAPd)LKALAEKTAKIIDEALKAA |
| SHP2 binder-Ile59PAPd | MAEERIVEITEAAMTTMLELIQKGGTEEELEKVVEEAAQQIVRLANEAGIPWSETARIV(PAPd)DALLAFLRKARQEVSQEIHDQLEVSAQNLIFAVGNLFESPP |
